# Biogeography and environmental drivers of bacterioplankton communities across Swiss alpine lakes

**DOI:** 10.64898/2026.12.08.772209

**Authors:** Anna Carratalà, Aina Astorch-Cardona, Lisa Morales, Jessica Aubuoy, Laetitia Monbaron, Jasmine S. Berg

## Abstract

Bacterioplankton are sensitive indicators of ecosystem perturbations, but they have been little studied in the context of alpine lake water quality monitoring. We characterized bacterioplankton present in 57 Swiss alpine lakes using 16S rRNA gene amplicon sequencing, integrated with geochemical, spatial, and catchment analyses. Catchment weathering group (derived from Ca/Na and Mg/Na molar ratios in the Gaillardet diagram) was the strongest predictor of bacterial community composition. Three geochemical lake types were identified by k-means clustering: a high-conductivity cluster, a metal and nutrient-enriched group, and a dilute low-solute group. Shannon diversity (but not Chao1 richness) correlated significantly with ionic concentrations associated with mafic weathering (Na, K, Mg, S) and differed significantly among weathering groups. A hierarchical community classification identified a universal core of 23 cosmopolitan OTUs present across all lake types. Accessory microbiome analyses revealed enrichment of *Algoriphagus* and *Rudanella* in high-conductivity lakes and of the iron oxidizer Leptothrix in metal- and nutrient-enriched lakes, with fecal indicators detected at one lake. After controlling for water chemistry, geographic distance remained a significant predictor of community dissimilarity. Together, these findings demonstrate that catchment weathering leaves a measurable imprint on alpine lake bacterioplankton through both community composition and predicted functional profile, and that the high-conductivity lakes harbor a persistent community larger than expected by chance, whereas the small number of metal- and nutrient-enriched lakes limits conclusions about their community filtering.

## 1. Introduction

Microbial communities, particularly bacterioplankton, form the base of food webs in aquatic ecosystems and drive key biogeochemical processes including the cycling of carbon, nitrogen, and phosphorus, organic matter degradation, and water purification ^1,2^. Even in alpine lakes, which are widely perceived as pristine and oligotrophic environments, one litre of water can contain several hundred million prokaryotic cells that play a central role in sustaining ecosystem productivity and resilience in cold, nutrient-poor conditions^3,4^. Microbial growth dynamics in alpine lakes are tightly linked to extreme physicochemical conditions, including prolonged snow and ice cover, intense UV radiation in summer, and chronically low nutrient availability ^5,6^. The high sensitivity of bacterioplankton to physicochemical variation makes them potentially powerful indicators of ecosystem perturbations^7,8^, yet their systematic use as biological indicators in alpine freshwater systems remains underdeveloped ^9^.

Despite their ecological importance, our understanding of bacterioplankton community dynamics in alpine lakes remains limited. Most existing studies have focused on individual lakes or short time series ^3–5^, and only a small number have examined microbial diversity across multiple alpine lakes simultaneously ^9–11^. Even fewer have assessed how large-scale environmental gradients, including altitude, catchment lithology, spatial context, and nutrient availability, jointly shape bacterial community composition across an alpine region^12,13^. This gap is particularly striking given the ecological and hydrological importance of alpine lakes as headwaters of river systems, freshwater reservoirs, and sentinels of global environmental change^14–16^. Furthermore, the concept of a core microbiome, defined as microbial taxa consistently present across a set of environments regardless of local conditions, has received little attention in alpine freshwater systems ^2,12^. While persistent microbial assemblages have been described in marine, soil, and gut ecosystems, their existence, composition, ecological significance, and relationship to geochemically structured accessory communities in alpine lakes remain largely unexplored^17–19^.

The geological and geochemical context of alpine catchments is a particularly understudied driver of lake bacterioplankton diversity. The European alps are characterised by complex geology, where rocks of contrasting mineralogy and weathering reactivity occur in close proximity and exert divergent geochemical influences on lake water chemistry. These include carbonates (dolomitic, sulfate-rich), granites, mafic rocks (silica-poor, iron and magnesium-rich rocks such as basalt and gabbro), and ophiolitic sequences; tectonic assemblages of mafic and ultramafic rocks (peridotite, gabbros, pillow basalts) representing fragments of ancient oceanic crust ^20,21^. This lithological heterogeneity can create gradients in ionic composition, conductivity, and trace element concentrations that may structure microbial communities independently of altitude and spatial position^22^. The Gaillardet diagram, which uses Ca/Na and Mg/Na molar ratios to classify catchment weathering regime relative to carbonate, granite, and basalt endmembers^23^, provides a framework for characterising the geochemical identity of lake catchments, perhaps providing further insights into bacterioplankton biogeography.

Swiss alpine lakes are among the most ecologically and socio-economically important mountain lake systems in the world, serving as freshwater reservoirs, tourist destinations, regulators of local climate, and habitats for diverse biological communities^24,25^. Many of these lakes face growing anthropogenic pressures from tourism^26^, ski resort development^27^, livestock grazing^28^, hydroelectric exploitation^29^, introduction of alien species^30,31^, and long-range transport of airborne contaminants ^32,33^, all of which can disrupt the fragile equilibrium of high-mountain lake environments^34^. Climate change is further modifying water temperature, ice-cover duration, mixing dynamics, and nutrient inputs^35–39^, while also driving the formation of new proglacial lakes^40^. These cumulative pressures make Swiss alpine lakes an important system in which to develop microbial community-based approaches to ecosystem monitoring and management^15,33^.

In this study, we aimed to catalogue bacterioplankton diversity and community composition across 57 high-altitude lakes in the Swiss Alps using 16S rRNA gene amplicon sequencing integrated with geochemical, spatial, and catchment analyses. We address four principal questions: (1) How do catchment weathering regime, water chemistry, and spatial context structure bacterioplankton diversity at the regional scale? (2) Does a consistent core microbiome exist across Swiss alpine lakes, and how does its distribution vary among geochemically distinct lake types? (3) How does bacteria diversity in the lakes respond to environmental gradients? (4) Can bacterioplankton community profiling serve as a biosignature of anthropogenic disturbance in alpine lakes? Our results identify catchment weathering regime as the strongest single predictor of bacterioplankton beta diversity across Swiss alpine lakes. We reveal a hierarchical community structure, from a universal core microbiome to geochemically structured communities to a large fraction of taxa showing no consistent association with any measured variable. The size of the persistent community differed among lake types, with implications for bacterioplankton-based biomonitoring of alpine freshwater systems.

## 2. Methods

### 2.1 Study area and lake selection

The Swiss Alps span the southern portion of Switzerland, extending from the Rhône Valley in the west to the Inn River Valley in the east. This mountain area is geologically diverse, comprising ancient crystalline basement rocks as well as more recent sedimentary formations. Shaped by extensive glacial and fluvial erosion, the alpine landscape features high peaks, deep valleys, and broad plateau. Ecologically, the Swiss Alps form a mosaic of habitats, ranging from alpine meadows to scree slopes, each supporting distinct plant and animal communities. The region contains thousands of lakes, many of which are glacial in origin, with some having formed only recently as retreating glaciers exposed new basins^40^. These high-altitude lakes, typically situated in cirques, hanging valleys, or along glacial troughs, vary substantially in size, depth, and water chemistry, creating diverse habitats for microbial colonization.

In this study, 57 lakes were sampled across 20 alpine regions, including Zermatt, Aletsch, Lötschental, Bellwald, Binntal, Arolla, Petit Combin, Verbier, Fionnay, Grand St Bernard, Nendaz, Chandolin, Grimentz, Zinal, Col des Mosses, Dents du Midi, Taney, Kandersteg, Pizol, and Val Sambuco. Lakes were grouped into geographic regions based on their location within named valleys or mountain massifs, as shown in Figure 1 and Table 1. Sampling was carried out during two field campaigns in 2021 and 2022. The selected lakes span an elevation range of 1,578 to 2,880 meters and a surface area range of 596 to 1,290,000 m^2^ encompassing a wide diversity of geological substrates, lake sizes, and hydrological regimes. This design provides a representative overview of the physicochemical and ecological diversity of Swiss alpine lakes.

**Figure 1.**
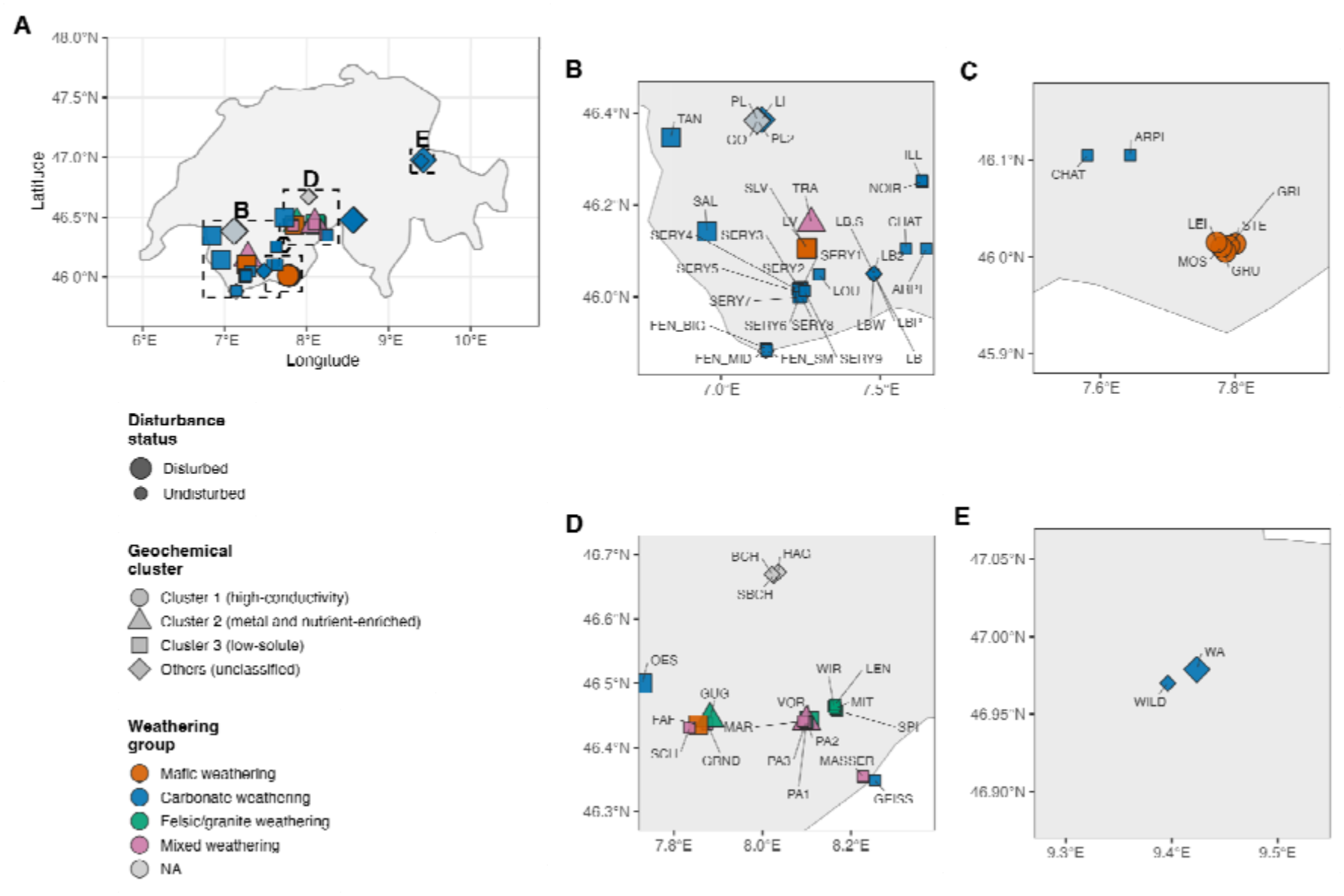
Geographic distribution of the 57 Swiss alpine lakes included in this study. (A) Overview map of Switzerland showing all sampled lakes. Point fill indicates Gaillardet weathering group (vermillion = mafic, blue = carbonate, teal = felsic/granite, pink = mixed); point shape indicates geochemical cluster (diamond = Cluster 1 high-conductivity, triangle = Cluster 2 metal/nutrient-enriched, circle = Cluster 3 low-solute, square = Others unclassified); point size indicates disturbance status (large = disturbed, small = undisturbed). Dashed boxes indicate regions shown in detail below. (B) Southwestern region (Petit Combin, Arolla, Nendaz). (C) Zermatt region showing the high-conductivity Cluster 1 lakes (vermillion diamonds) on the Zermatt-Saas ophiolite. (D) Central region (Aletsch, Lötschental, Binntal). (E) Eastern region (Pizol). Coordinates are in decimal degrees (WGS84).

**Table 1.** List of sampling sites included in this study. Each sampled lake is listed with the complete lake name and the working acronym used in the study.

| **Name** | **Lake** | **Altitude** | **Region** | **Date** |
|---|---|---|---|---|
| **STE** | Stellisee | 2543 | Zermatt | 02.09.21 |
| **GRI** | Grindjesee | 2335 | Zermatt | 02.09.21 |
| **GRU** | Grünsee | 2299 | Zermatt | 02.09.21 |
| **MOS** | Mossjesee | 2141 | Zermatt | 02.09.21 |
| **LEI** | Leisee | 2234 | Zermatt | 02.09.21 |
| **TRA** | Tracouet | 2174 | Nendaz | 12.09.21 |
| **GRND** | Grundsee | 1846 | Lötschental | 17.09.21 |
| **GUG** | Guggisee | 2014 | Lötschental | 17.09.21 |
| **FAF** | Faflersee | 1801 | Lötschental | 17.09.21 |
| **SCH** | Schwarzsee | 1865 | Lötschental | 17.09.21 |
| **SPI** | Spilsee | 2402 | Bellwald | 02.10.21 |
| **MIT** | Mittelsee | 2552 | Bellwald | 02.10.21 |
| **WIR** | Wirbulsee | 2659 | Bellwald | 02.10.21 |
| **LEN** | Lengsee | 2711 | Bellwald | 02.10.21 |
| **LV** | Lac des Vaux | 2547 | Verbier | 08.10.21 |
| **SLV** | Small Lac des Vaux | 2547 | Verbier | 08.10.21 |
| **OES** | Oeschinensee | 1581 | Kandersteg | 09.10.21 |
| **VOR** | Vordersee "Marjalen-Stausee" | 2353 | Aletsch | 15.10.21 |
| **PA1** | Petit Aletsch 1 (PA1) | 2343 | Aletsch | 15.10.21 |
| **PA2** | Petit Aletsch 2 (PA2) | 2346 | Aletsch | 15.10.21 |
| **PA3** | Petit Aletsch 3 (PA3) | 2334 | Aletsch | 15.10.21 |
| **MAR** | Märjelensee | 2303 | Aletsch | 15.10.21 |
| **SAL** | Lac de Salanfe | 1925 | Dents du Midi | 19.10.21 |
| **LB** | Lac Bleu | 2090 | Arolla | 25.10.21 |
| **LBW** | Lac Bleu winter | 2090 | Arolla | 12.02.21 |
| **LOU** | Lac de Louvie | 2213 | Fionnay | 03.06.22 |
| **TAN** | Lac de Taney | 1404 | Col de Taney | 15.06.22 |
| **CHAT** | Lac de Chateaupré | 2357 | Grimentz | 26.06.22 |
| **NOIR** | Lac Noir | 2501 | Leuk | 08.07.22 |
| **ILL** | Lac Tsarmina | 2387 | Leuk | 08.07.22 |
| **ARPI** | Lac Arpittetaz | 2231 | Zinal | 09.07.22 |
| **MASSER** | Lac Massersee | 2130 | Binn | 03.08.22 |
| **GEISS** | Lac Geissenpfadsee | 2426 | Binn | 03.08.22 |
| **SERY1** | Sery 1 | 2487 | Petit Combin | 10.08.22 |
| **SERY2** | Sery 2 (Goli des Otanes) | 2554 | Petit Combin | 10.08.22 |
| **SERY3** | Sery 3 (Goli de Rogneux) | 2594 | Petit Combin | 10.08.22 |
| **SERY4** | Sery 4 | 2668 | Petit Combin | 10.08.22 |
| **SERY5** | Sery 5 (Goli d'Aget) | 2760 | Petit Combin | 10.08.22 |
| **SERY6** | Sery 6 | 2860 | Petit Combin | 10.08.22 |
| **SERY7** | Sery 7 | 2880 | Petit Combin | 10.08.22 |
| **SERY8** | Sery 8 | 2713 | Petit Combin | 10.08.22 |
| **SERY9** | Sery 9 | 2376 | Petit Combin | 10.08.22 |
| **FEN_BIG** | Lac fenêtre (big lake) | 2460 | Gd St Bernard | 27.07.22 |
| **FEN_MID** | Lac fenêtre (middle lake) | 2496 | Gd St Bernard | 27.07.22 |
| **FEN_SM** | Lac fenêtre (small lake) | 2513 | Gd St Bernard | 27.07.22 |
| **SBCH** | Small Bachalpsee | 2260 | Grindelwald | 25.08.22 |
| **HAG** | Hagelseeli | 2340 | Grindelwald | 25.08.22 |
| **BCH** | Bachsee | 2267 | Grindelwald | 25.08.22 |
| **WA** | Wangsersee | 2209 | Pizol | 26.09.22 |
| **WILD** | Wildsee | 2442 | Pizol | 26.09.22 |
| **SA** | Sassolo | 2076 | Val Sambuco | 27.09.22 |
| **SUP** | Superiore | 2132 | Val Sambuco | 27.09.22 |
| **SCU** | Scuro | 2258 | Val Sambuco | 27.09.22 |
| **NAR** | Naret | 2303 | Val Sambuco | 27.09.22 |
| **LI** | Lioson | 1848 | Col de Mosses | 30.09.22 |
| **PL** | Petit lac Lioson | 1848 | Col de Mosses | 30.09.22 |
| **PL2** | Petit lac Lioson 2 | 1848 | Col de Mosses | 30.09.22 |
| **GO** | Gouille Lioson | 1848 | Col de Mosses | 30.09.22 |
| **LB2** | Lac Bleu (left side) | 2090 | Arolla | 01.10.22 |

### 2.2 Water sampling and physicochemical characterization

Snapshot surface water samples were collected from the studied lakes across two summer field campaigns conducted in September–October 2021 and June–September 2022 (Figure 1). Most lakes are located within the Rhône watershed. Lakes were accessed on foot on different days, with hiking routes designed to cover ecologically diverse lake types across the study region. The Lac Bleu (LB) in Arolla was additionally sampled in two sub-basins and in February 2021 to further investigate spatial and seasonal variability of community diversity and composition. The list of lakes, together with relevant metadata is provided in Table 1, and the complete dataset information is provided in Table S1.

At each site, in situ measurements of water temperature, pH, conductivity, and dissolved oxygen were recorded using a multiparameter probe (Multi 3034 Set F, WTW, Germany). Two liters of surface water were collected using a telescopic sampling pole and pre-rinsed polyethylene bottles (rinsed three times with lake water prior to sampling). For microbial analysis, 1 L of water was filtered onsite through a Sterivex™ 0.22 µm capsule filter (Millipore, USA) using a battery-powered peristaltic pump (Field Flow Compact, RVA Synergies). Filters were transported to the laboratory and stored at -20°C until DNA extraction.

For biogeochemical analyses, a 50 mL subsample was filtered through a 0.22 µm membrane (Chromafil® Xtra PES-20725, Macherey-Nagel, Germany) and stored at -20°C. Dissolved anions (Cl⁻, SO₄²⁻, NO₃⁻, PO_4_^3-^) were measured using ion chromatography (Metrohm 930 Compac IC flex) equipped with a Metrosep A Supp 7 250/4 column. Concentrations of main dissolved elements (Ca, K, Fe, Mg, Na, Al, and others) were determined on acidified filtered samples (one drop concentrated HNO₃) using Inductively Coupled Plasma Optical Emission Spectroscopy (ICP-OES, Agilent 5800). All laboratory analyses included appropriate blanks and standards to ensure data quality and detection limits for IC and ICP-OES were 0.02mg/L (0.05mg/L for Cl^−^, NO_3_^-^, SO_4_^2-^) and 0.01 mg/L, respectively. Because phosphate concentrations can become relevant for eutrophication at concentrations as low as 0.02-0.05 mg/L, we re-sampled a subset of lakes, including lakes with detectable P levels, in Nov 2024 and Sept 2026 to measure both particulate and dissolved PO_4_^3-^ photometrically by the ammonium-molybdate blue method using a path length of 10 cm. The detection and quantification limits for this method were 0.002 mg P/L and 0.007 mg P/L respectively. These new samples were analysed independently of the 2021–2022 samples; dissolved P (0.22 µm filtered) is given in Table S1B. Water chemistry data for the studied lakes are provided in Table S1.

### 2.3 DNA extraction and 16S rRNA gene amplicon sequencing

DNA was extracted from the Sterivex™ filters by opening the cartridge housings and processing the filter membranes using the DNeasy® PowerWater® Kit (Qiagen, Hilden, Germany), following the manufacturer’s instructions. Prior to library preparation, DNA concentration was quantified using a Qubit® fluorometer and the Qubit™ 1X dsDNA High Sensitivity Assay Kit (Thermo Fisher Scientific, USA). Samples were then dispatched to Fasteris SA (Genesupport, Geneva, Switzerland) for library construction and Illumina MiSeq sequencing.

PCR amplification targeted the V3–V4 region of the 16S rRNA gene using primers 341F (51l-CCTACGGGNGGCWGCAG-31l) and 805R (51l-GACTACHVGGGTATCTAATCC-31l), amplifying a fragment of approximately 460 bp. Amplicons were sequenced on an Illumina MiSeq platform using paired-end 2 × 300 bp chemistry, yielding an approximate 140 bp overlap between forward and reverse reads to ensure high-quality merging.

Raw reads were processed using the Metafast in-house pipeline at Fasteris. Specifically, quality trimming and adapter removal were performed with Trimmomatic^41^ (v.0.32) using the ILLUMINACLIP utility (seed mismatches = 2; palindrome clip threshold = 30; simple clip threshold = 10; minimum adapter length = 1; keep both reads = yes), followed by sliding window trimming (window size = 4 bases, minimum average quality = 5) and removal of reads shorter than 10 bases. Paired reads were merged using ea-utils (v.1.1.2, revision 537), requiring a minimum overlap of 6 bases and allowing up to 8% mismatches in the overlapping region. Taxonomic assignment was performed by direct read-to-reference mapping against the SILVA^42^ 138.1 Ref NR99 database using the Burrows-Wheeler Aligner^43^ (BWA v.0.7.5a), with no indels allowed and a maximum of four mismatches per read. OTU abundances were quantified as the number of reads mapped to each reference OTU. This approach represents closed-reference OTU picking, where reads are assigned to existing SILVA reference sequences rather than clustered de novo. High-throughput 16S rRNA gene amplicon sequencing generated 12,371,285 total reads across 59 samples prior to rarefaction, with a mean of 209,683 reads per sample (range: 19,758–690,738), yielding 9,288 OTUs before rarefaction. Six samples with fewer than 50,000 reads after removal of chloroplast and mitochondrial sequences were excluded (FEN_SM, SUP, GO, PL2, SCU and SA), and the remaining 53 samples were rarefied to 50,000 reads per sample, retaining 6,146 OTUs for downstream analyses. Sampling completeness was assessed using Good’s coverage, which estimates the proportion of total OTUs captured per sample.

### 2.4 Geochemical lake classification

To summarize environmental variation across the sampled lakes and provide a geochemical grouping framework for the exploration of microbial community composition, lakes were classified based on their physicochemical similarity. All analyses were performed in R (version 4.4.2 (2024-10-31)) within the RStudio environment, using the packages tidyverse^46^, factoextra^47^, cluster^48^, corrplot^49^, and dplyr^50^.

Environmental data (Table S1) were preprocessed by excluding rows with missing values. One sample collected in February 2021 (Lac Bleu winter, LBW) was excluded from clustering due to its collection outside the summer sampling window but it was retained in the diversity and core microbiome analyses (it was excluded from the multivariate analyses described in section 2.5). Ten physicochemical variables were kept for clustering: pH, and the dissolved element concentrations of calcium (Ca), potassium (K), sodium (Na), magnesium (Mg), sulfur (S), iron (Fe), aluminium (Al), manganese (Mn), and phosphorus (P). Altitude was excluded as a geographic rather than chemical variable and conductivity was excluded due to strong collinearity with calcium (Spearman r = 0.97; Figure S1). The retained variables were standardized using z-score normalization prior to clustering.

Exploratory data analysis included a Spearman rank correlation matrix and Principal Component Analysis (PCA) to summarize the main gradients of environmental variation across lakes. The optimal number of clusters (k=3) was selected based on average silhouette width analysis^51^ implemented in the cluster R package^47^, visual inspection of the PCA, and ecological interpretability of the resulting groups. K-means clustering was performed with k = 3 using the kmeans() function (25 random starts, set.seed(42)). Eighteen samples for which complete physicochemical data were unavailable could not be assigned to any cluster and were retained in all subsequent analyses as an unclassified group (hereafter named "Others"). Hierarchical clustering using Ward’s method (hclust() with "ward.D2") was additionally conducted to validate grouping patterns^52^.

To validate the geochemical cluster assignments and characterize the main weathering processes driving lake chemistry, a Gaillardet diagram was constructed using log_10_-transformed Ca/Na and Mg/Na molar ratios following Gaillardet et al. (1999)^23^. Lakes were classified into four weathering groups based on their position relative to the three weathering endmembers: mafic (log₁₀(Ca/Na) between −0.8 and 0, and log₁₀(Mg/Na) ≥ 0.2), carbonate (log₁₀(Ca/Na) > 0.5), felsic (log₁₀(Ca/Na) < −0.6 and log₁₀(Mg/Na) < 0.0), and mixed (all remaining lakes).

Additional catchment morphometric variables (mean catchment slope, elevation range, catchment surface area, and catchment-to-lake area ratio) were extracted from the delineated catchments and tested as potential predictors of bacterioplankton community composition. Bioclimatic variables (WorldClim v2.1 at 2.5 arc-minute resolution^53^) were extracted for each lake location, including temperature seasonality (BIO4), precipitation seasonality (BIO15), and annual precipitation (BIO12), and similarly tested as environmental predictors.

To provide geological context for the geochemical clusters, dominant bedrock type was assigned to each lake catchment based on systematic queries of the Swiss Federal Office of Topography (swisstopo) national geological map (GeoCover vector dataset; map.geo.admin.ch). Lake catchments were delineated from a digital elevation model (DEM; ∼76 m resolution) downloaded via the elevatr R package^54^ using WhiteboxTools, and the underlying lithology was queried at multiple points per catchment using the swisstopo REST API. Bedrock units were classified into four categories: mafic/ultramafic (n = 18), carbonate (n = 17), felsic (n = 16), and siliciclastic (n = 10). Where multiple rock types were present, dominant bedrock was assigned using a pragmatic weathering influence priority rule (carbonate > mafic/ultramafic > felsic > siliciclastic), which reflects the relative geochemical influence of each lithology on lake water chemistry in alpine catchments rather than strict mineral dissolution rates. We acknowledge that siliciclastic reactivity varies with composition and that this classification represents a simplification. For five lakes where catchment delineation returned only unconsolidated surface deposits, dominant bedrock was assigned by manual inspection of the swisstopo geological map viewer. The association between geochemical cluster membership and Gaillardet weathering group was tested using Fisher’s exact test with Monte Carlo simulation (9,999 replicates).

### 2.5 Bioinformatic processing and statistical analyses

Sequencing data were processed and analyzed in R (version 4.4.2) within the RStudio environment^44^. Taxonomic abundance tables, sample metadata, and phylogenetic information were integrated into a phyloseq object using the phyloseq package^55^. Prior to analysis, sequences classified as chloroplasts, mitochondria, or not assigned to Bacteria were removed. Relative abundances of bacterial taxa were visualized at multiple taxonomic levels using bar plots and heatmaps implemented in ggplot2^56^ and microeco^57^.

#### Alpha diversity

Alpha diversity was estimated per sample using observed OTU richness, the Shannon and Chao1 diversity indexes. Pielou’s evenness was calculated as J = H1l/ln(S), where H1l is the Shannon index and S the observed number of OTUs. Sampling completeness was evaluated using Good’s coverage. Regional species accumulation was assessed by plotting cumulative OTU richness as a function of the number of samples added, to determine whether the full diversity of the dataset had been adequately captured. Gamma diversity was calculated as the total number of unique OTUs detected across all samples, and Whittaker’s multiplicative beta diversity was derived as the ratio of gamma to mean alpha diversity. Differences in alpha diversity among geochemical clusters and Gaillardet weathering groups were tested using Kruskal-Wallis tests, and between disturbed and undisturbed lakes using Mann–Whitney U tests. Spearman rank correlations were used to assess relationships between alpha diversity and continuous environmental and spatial variables (latitude, longitude, altitude, and lake surface area). All alpha diversity analyses were performed using the microeco^57^ and microbiome^58^ packages.

#### Beta diversity and environmental drivers

Beta diversity was quantified using Bray-Curtis dissimilarity calculated from rarefied OTU tables (SILVA 138.1 Ref NR99, 99% identity) and visualized by Non-metric Multidimensional Scaling (NMDS; function metaMDS in vegan, k=2, trymax=100). The multivariate tests described below (PERMANOVA, variation partitioning, Mantel tests and dbRDA) used the 41 samples with complete data for all predictors (Cluster 1, n = 6; Cluster 2, n = 3; Cluster 3, n = 32), after exclusion of the winter Lac Bleu sample (LBW).

All candidate predictors were tested independently using PERMANOVA (vegan::adonis2, 9,999 permutations, by="term"), including individual water chemistry variables (Ca, Na, K, Mg, S, Fe, Al, Mn, P, pH, conductivity, temperature, dissolved oxygen), spatial variables (latitude, longitude, altitude, lake surface area), categorical variables (Gaillardet weathering group, geochemical cluster, disturbance status), and sampling date (day of year, DOY). Prior to sequential modelling, predictors were screened for collinearity by stepwise removal of the variable with the highest variance inflation factor (VIF) until all values were below 5^59^. Ca (VIF 43.5), Mg (26.6), S (12.1), Mn (7.5) and Na (5.1) were removed from the sequential models in this way (all of these variables were still used for clustering). The procedure also flagged latitude (VIF 9.8); because latitude and longitude are collinear along the SW-NE gradient of the study area, both were retained as a spatial block (VIF 9.7 and 5.7 in the final model), and term-by-term results for these two variables should be interpreted jointly. Four PERMANOVA models were constructed: spatial and morphometric variables alone (latitude, longitude, altitude, lake surface area), water chemistry variables alone (K, Fe, Al, P, pH, conductivity, temperature, dissolved oxygen), both blocks together, and a full model that additionally included weathering group, geochemical cluster and disturbance status (Table S2). Because R² increases with the number of predictors, we also report adjusted R² (R²adj = 1 − (1 − R²)(n − 1)/(n − k − 1), where n is the number of lakes and k the degrees of freedom of the term or model). P-values from the standalone tests of individual predictors were adjusted for multiple testing using the Benjamini–Hochberg procedure. Variation partitioning was performed using the varpart function in the vegan R package to separate pure spatial, pure chemical, shared, and unexplained fractions of community variance. Homogeneity of multivariate dispersions was assessed using the betadisper function and interpreted alongside PERMANOVA results. Distance-decay relationships were assessed using simple and partial Mantel tests (Spearman correlation; 999 permutations, or 9,999 for the core and accessory fractions). Catchment morphometric variables (mean slope, elevation range, catchment area, catchment-to-lake ratio) and bioclimatic variables (WorldClim v2.1: temperature seasonality BIO4, precipitation seasonality BIO15, annual precipitation BIO12) were additionally tested as standalone predictors.

#### Core and accessory microbiome

The core microbiome was defined as bacterial taxa detected at a minimum relative abundance of 0.001% in at least 65% of samples. Core taxa were identified by calculating per-OTU prevalence and mean relative abundance across all rarefied samples using a detection threshold of 0.001% (1×10⁻⁵). To assess robustness of core microbiome composition to threshold selection, prevalence thresholds were varied from 50% to 85% and mean relative abundance thresholds from 0.01% to 1.59%. A hierarchical classification was applied to partition the full OTU pool into mutually exclusive community fractions based on prevalence within defined groups: (1) universal core: OTUs meeting the core definition across all lakes; (2) cluster-specific core: OTUs meeting the core definition within at least one geochemical cluster but not universally; (3) weathering-specific core: OTUs meeting the core definition within at least one Gaillardet weathering group but not in any cluster; and (4) truly accessory: all remaining OTUs showing no consistent association with any grouping variable. Cluster-specific and weathering-specific cores were calculated separately for each cluster (C1, C2, C3) and weathering group (mafic, carbonate, felsic, mixed) using the same prevalence and detection thresholds as the universal core. Because the prevalence rule makes cores larger in small groups, observed core sizes per cluster (excluding the universal core) were compared with those of 1,000 random groups of lakes of the same size. Differentially enriched genera among geochemical clusters were identified at the genus level using LEfSe (Linear Discriminant Analysis Effect Size), applying a non-parametric Kruskal-Wallis test followed by pairwise Wilcoxon tests and Linear Discriminant Analysis. Only taxa meeting both significance (adjusted p < 0.05, Benjamini–Hochberg) and effect size (LDA score ≥ 2.0) criteria are reported. LEfSe was run on all genera of the classified samples, with a fixed random seed (42). All core and accessory microbiome analyses were performed using the microeco^57^ package. To assess whether environmental drivers differed across community fractions, all analyses to identify environmental drivers of community assemblage were repeated independently on three community subsets: (1) the full community (all 6,146 OTUs); (2) the universal core community (23 OTUs, ≥65% prevalence, ≥0.001% detection); and (3) the accessory community (6,123 OTUs excluding the universal core). Standalone PERMANOVA models (9,999 permutations), variation partitioning, and simple Mantel tests were conducted for each tier using identical predictor sets.

#### Predicted functional profiles

Predicted ecological functions of bacterioplankton communities were inferred using the FAPROTAX database implemented in the microeco R package^57,60^. FAPROTAX assigns ecological functions to taxa based on published metabolic traits of cultured relatives, using genus-level taxonomy as input. Functional group abundances were calculated as the summed relative abundance of OTUs assigned to each functional group per sample. Eleven functional groups were selected a priori based on their established relevance to freshwater lake biogeochemistry: iron cycling (dark iron oxidation, dissimilatory iron reduction), sulfur cycling (dissimilatory sulfate reduction, dark sulfide oxidation), nitrogen cycling (aerobic ammonia oxidation, aerobic nitrite oxidation, denitrification), carbon cycling (fermentation, methylotrophy), and primary production (oxygenic photoautotrophy, Fe-oxidizing anoxygenic photoautotrophy). These functions were selected to capture the main biogeochemical gradients expected across geochemical clusters and weathering groups, particularly contrasting iron, sulfur, and organic carbon concentrations, differences in nitrogen cycling intensity, and light availability affecting photosynthetic capacity. Differences in predicted functional group abundance were tested independently by geochemical cluster membership (Cluster 1 n=6, Cluster 2 n=3, Cluster 3 n=33; excluding unclassified lakes) and by weathering group (mafic n=9, carbonate n=25, felsic n=7, mixed n=7; five samples without Ca, Na or Mg data were left unclassified) using Kruskal-Wallis tests, with Benjamini-Hochberg correction across the eleven functions within each grouping. Functions showing significant differences (p < 0.05) were further examined with pairwise Wilcoxon rank-sum tests with Benjamini-Hochberg correction. Analyses of the universal core microbiome (23 OTUs) were conducted separately to characterize the functional profile of the persistent community fraction.

## 3. Results

### 3.1 Lake physicochemical characterization and geochemical clustering

Of the 61 samples collected across 57 lake sites, 43 lakes had complete data for the ten physicochemical variables used in clustering. Correlation analysis using the available physicochemical variables (Figure S1) revealed expected relationships among major ions. Specifically, conductivity was strongly correlated with Ca (Spearman r = 0.939) and was therefore excluded from clustering. Altitude showed negative correlations with ionic concentrations (r = −0.22 to −0.48), consistent with lower weathering distances at higher elevations. pH correlated positively with Ca and Mg (r = 0.43–0.57). Al, Fe, and Mn were moderately intercorrelated (r = 0.45–0.55); Mn provided a more analytically robust measure of metal enrichment than Fe, as iron concentrations were near our detection limits (0.01 mg/L) in most lakes.

The studied lakes were classified into three geochemically distinct clusters using k-means clustering based on ten independent physicochemical variables. The remaining 18 samples could not be assigned to a cluster and are hereafter referred to as the unclassified group ("Others"): 14 independent lake sites for which physicochemical data were incomplete (FEN_MID, SBCH, HAG, BCH, WA, WILD, SA, SUP, SCU, NAR, LI, PL, PL2, GO), and four additional samples collected at Lac Bleu representing seasonal and spatial replicates of the same site (LBW, LB.S, LBP, LB2). Two of these samples (LB.S and LBP) were not sequenced and six were excluded for low read depth (see Methods), so 53 samples were used in the microbial analyses. The resulting cluster assignments and corresponding environmental profiles are presented in Figure 2. Cluster 1, hereafter referred to as the high-conductivity cluster (Figure 2A-C, Table S1), was characterized by the highest conductivity and concentrations of magnesium, sodium, potassium and sulfur among the three clusters. This cluster comprised six lakes: Stellisee (STE), Grindjesee (GRI), Grünsee (GRU), Mossjesee (MOS), Leisee (LEI), and Lac Bleu (LB). Five of these lakes are situated in the Zermatt region and four of them lie within catchments classified as mafic bedrock, consistent with their location within the Zermatt-Saas ophiolite, one of the best preserved ophiolite areas in the Alps. Lac Bleu (Arolla) lies outside the Zermatt region but plots near the mafic/basalt endmember on the Gaillardet weathering diagram (Figure 2B), suggesting a similar mafic weathering influence. Nonetheless, most of the Ca^2+^, Mg^2+^, and SO_4_^2-^ likely comes from dissolution of Triassic dolomite visible as outcrops in the Zermatt catchment and likely present in the subsurface of the Arolla catchment. The geochemical affinity of all six Cluster 1 lakes with mafic weathering was also confirmed by the Gaillardet weathering diagram, in which all six lakes plot exclusively within the mafic weathering group, the only cluster to show such unambiguous weathering group coherence (Fisher’s exact test, p = 0.0001). Silhouette analysis indicated strong internal cohesion for this cluster (mean silhouette width = 0.536; Figure S2).

**Figure 2.**
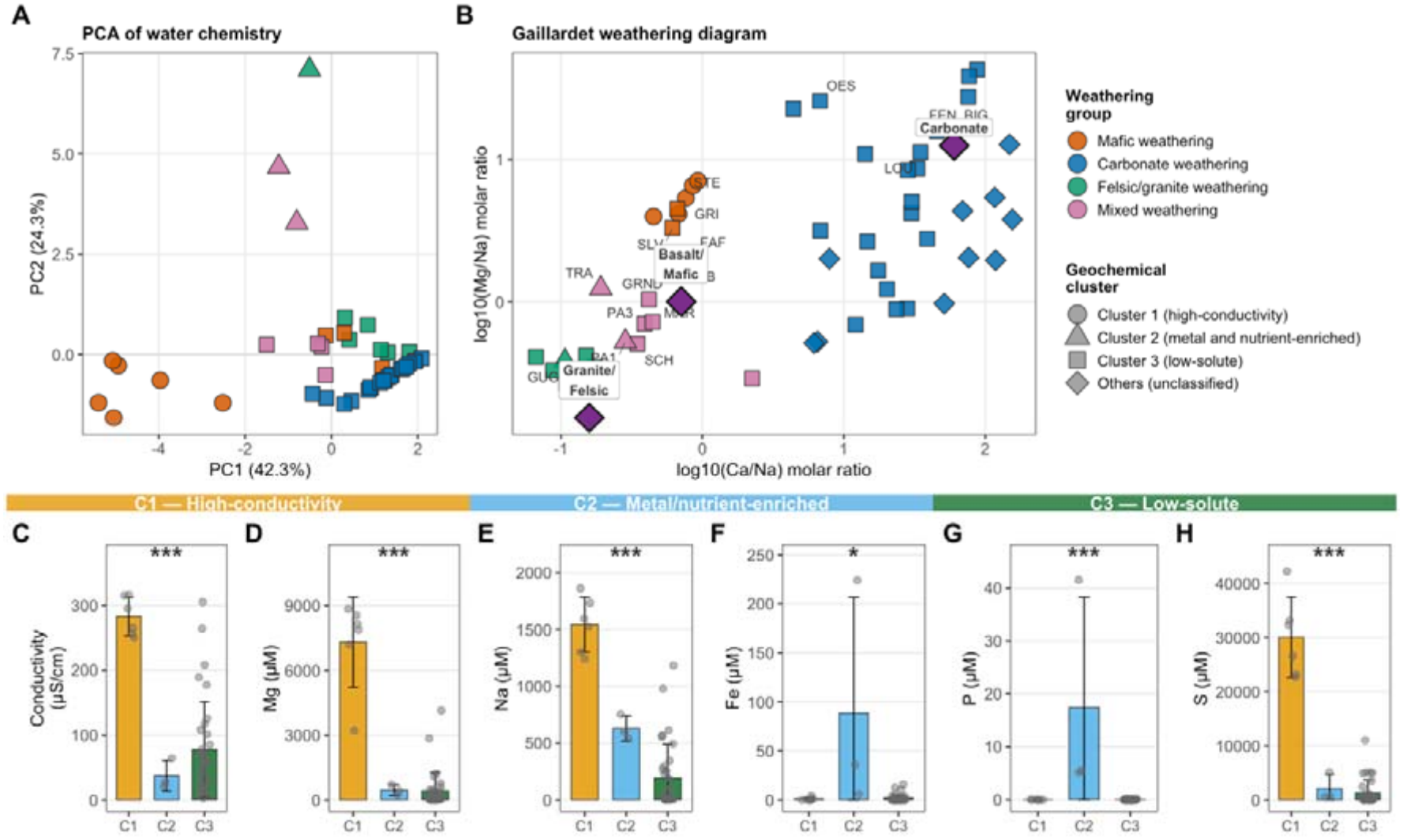
Geochemical clustering and comparison of water chemistry among clusters. (A) Principal component analysis (PCA) of lake water chemistry based on ten physicochemical variables (pH, Ca, K, Na, Mg, S, Fe, Al, Mn, P). PC1 and PC2 explain 42.3% and 24.3% of total variance respectively. (B) Gaillardet weathering diagram showing log10(Ca/Na) versus log10(Mg/Na) molar ratios. Purple diamonds indicate the three theoretical weathering endmembers (carbonate, granite/felsic, basalt/mafic). In both panels, point fill indicates Gaillardet weathering group and point shape indicates geochemical cluster. Lakes plotting near classification boundaries are labelled. (C–H) Mean concentrations (± SD) of six key physicochemical variables across the three geochemical clusters (C1 = high-conductivity, C2 = metal/nutrient-enriched, C3 = low-solute), with individual lake values shown as grey points. Asterisks indicate significant pairwise differences among clusters (Kruskal-Wallis test; * p < 0.05, ** p < 0.01, *** p < 0.001). Bar colors correspond to geochemical cluster as shown in the color strip above panels C–H.

Cluster 2, referred to as the metal and nutrient-enriched cluster, was characterized by elevated concentrations of phosphorus, manganese, iron, and aluminum (Figure 2A-C, Table S1). This cluster comprised only three lakes: Tracouet (TRA), Guggisee (GUG), and Petit Aletsch 1 (PA1) which are located across three regions (Nendaz, Lötschental, and Aletsch). All three lakes showed evidence of some degree of anthropogenic disturbance. Specifically, lake Tracouet is located adjacent to a touristic resort, Guggisee experiences cattle grazing directly at the water’s edge, and Petit Aletsch 1 has a tourist sanitary facility installed in its immediate vicinity. All three lakes were grouped to the felsic or mixed weathering location on the Gaillardet diagram (Figure 2B). Silhouette analysis indicated weak internal cohesion for this cluster (mean silhouette width = −0.058; Figure S2), with all three lakes lying closer in multivariate space to the dilute baseline cluster than to one another. Cluster 2 is therefore interpreted with caution and is best understood as a small set of chemically disturbed lakes occupying the high-metal and high-nutrient tail of the broader geochemical gradient, rather than discrete geochemical lake type. In addition, in the samples collected and analysed in 2026, dissolved P exceeded the Swiss water quality objective for lakes (0.02 mg P/L) at only one site, Petit Aletsch 2 (0.040 mg P/L), whereas it was close to or below the quantification limit in the other lakes re-sampled (Table S1B).

Cluster 3, referred to as the low-solute cluster, comprised most classified lakes (n = 34) and was characterized by low-to-intermediate concentrations of major ions and metals relative to Clusters 1 and 2, suggesting a dilute, oligotrophic chemical signature typical of high-altitude systems (Figure 2A-C). The weathering group composition of Cluster 3 was heterogeneous, spanning carbonate (59%), felsic (18%), mixed (15%), and mafic (9%) weathering groups, reflecting the broad lithological diversity of many Swiss alpine catchments (Figure 2B). Despite its large size and internal geochemical heterogeneity, this cluster showed strong internal cohesion (mean silhouette width = 0.604; Figure S2), indicating that the group is clearly distinct from the high-conductivity and metal/nutrient-enriched clusters. Lakes in this cluster included: Faflersee (FAF), Schwarzsee (SCH), Spilsee (SPI), Mittelsee (MIT), Wirbulsee (WIR), Lengsee (LEN), Lac des Vaux (LV), Small Lac des Vaux (SLV), Oeschinensee (OES), Vordersee (VOR), Petit Aletsch 2 and 3 (PA2, PA3), Marjelensee (MAR), Lac de Salanfe (SAL), Lac de Louvie (LOU), Lac de Taney (TAN), Lac de Chateaupré (CHAT), Lac Noir (NOIR), Illsee (ILL), Lac Arpittetaz (ARPI), Massersee (MASSER), Geisspfadsee (GEISS), Grundsee (GRND), and Sery lakes 1–9 (SERY1–SERY9), and the Big and Small Lacs de Fenêtre(FEN BIG, FEN SM).

### 3.2 Sequencing output and alpha diversity

High-throughput 16S rRNA gene amplicon sequencing generated 12,371,285 total reads across 59 samples prior to rarefaction, with a mean of 209,683 reads per sample (range: 19,758–690,738). OTU clustering against the SILVA 138.1 Ref NR99 database at 99% identity yielded 9,288 OTUs before rarefaction. Species richness, estimated using the Chao1 index, varied considerably across lakes, ranging from 130 OTUs (Oeschinensee, Kandersteg) to 2,457 OTUs (Grindjesee, Zermatt), with a mean of 718 OTUs per lake. Chao1 richness, shown in Figure S3B, did not differ significantly among geochemical clusters (Kruskal-Wallis, χ²=4.47, df=2, p=0.107), between disturbed and undisturbed lakes (Mann–Whitney U test, W = 397, p = 0.174), nor was significantly correlated with spatial gradients of latitude (Spearman’s ρ = 0.040, p = 0.777), longitude (ρ = 0.103, p = 0.461), or altitude (ρ = 0.043, p = 0.762). No significant species-area relationship was detected (ρ = −0.002, p = 0.989). Despite the absence of significant differences, lakes in the high-conductivity and metal and nutrient-enriched clusters tended toward higher median richness (Chao1 = 1,082 and 993, respectively) compared to the low-solute cluster (Chao1 = 472).

Shannon diversity ranged from 1.487 (SERY4, Petit Combin) to 4.692 (PL, Col de Mosses) and did not differ significantly among geochemical clusters (χ²=4.58, df=2, p=0.101, Figure S3C). However, Shannon diversity differed significantly among Gaillardet weathering groups (χ² = 11.10, df = 3, p = 0.011, n = 48 lakes with a weathering classification; Figure S3D), with mafic weathering lakes showing the highest median Shannon diversity and carbonate weathering lakes the lowest. Shannon index was also significantly higher in disturbed than undisturbed lakes (Mann–Whitney U test, W = 451, p = 0.017; Figure 3C). In contrast to Chao1, Shannon diversity showed significant positive correlations with ionic concentrations associated with mafic and mixed weathering (Figure 3A): sodium (ρ = 0.396, p = 0.005), potassium (ρ = 0.394, p = 0.005), sulfur (ρ = 0.366, p = 0.010), magnesium (ρ = 0.358, p = 0.013), and aluminium (ρ = 0.352, p = 0.020), and a significant negative correlation with the Ca/Na molar ratio (ρ = −0.362, p = 0.012), a geochemical indicator of carbonate weathering dominance. Longitude (ρ = 0.345, p = 0.011) and latitude (ρ = 0.275, p = 0.046) also showed significant positive correlations with Shannon diversity. No significant correlations were found between Shannon diversity and altitude, temperature, conductivity, iron, phosphorus, dissolved oxygen, or lake surface area (all p > 0.05; Figure 3A). Observed OTU richness was not significantly correlated with any of these ions, longitude, latitude or Ca/Na (all p > 0.19), whereas Pielou’s evenness showed weaker positive correlations with sulfur (ρ = 0.314, p = 0.030), magnesium (ρ = 0.320, p = 0.027) and aluminium (ρ = 0.333, p = 0.029), suggesting that the Shannon pattern reflects evenness rather than the number of OTUs.

**Figure 3.**
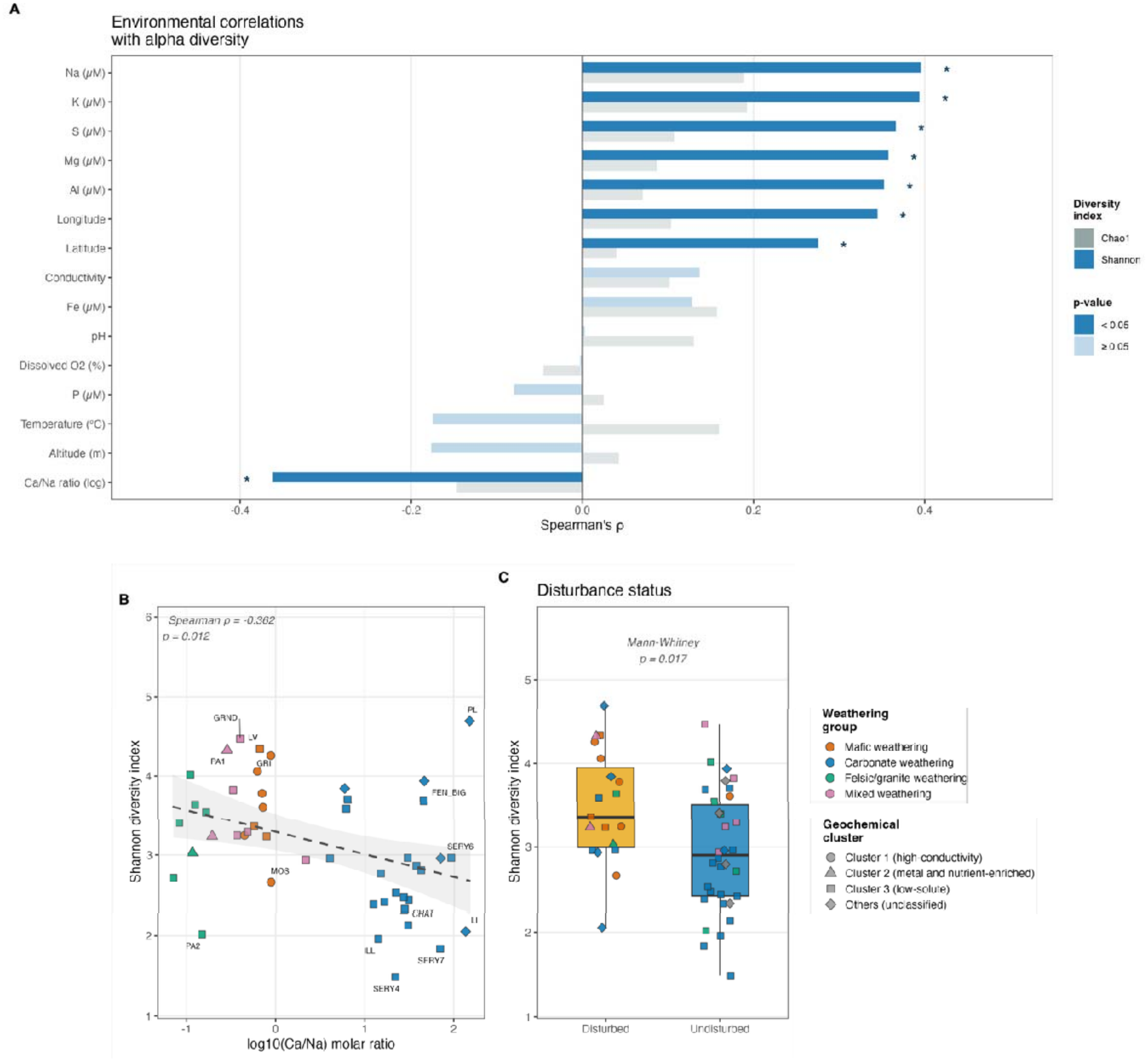
Alpha diversity of bacterioplankton communities and environmental correlates. (A) Spearman rank correlation coefficients (ρ) between environmental variables and Chao1 species richness (grey) and Shannon diversity (blue). Solid bars indicate significant correlations (p < 0.05); faded bars are non-significant. Chao1 was uncorrelated with all variables; Shannon showed significant positive correlations with mafic weathering-associated ions (Na, K, S, Mg, Al), longitude and latitude, and a significant negative correlation with the Ca/Na molar ratio. (B) Shannon diversity versus log10(Ca/Na) molar ratio (ρ = −0.362, p = 0.012). Point color indicates Gaillardet weathering group and point shape indicates geochemical cluster. (C) Shannon diversity by disturbance status (Mann–Whitney U test, p = 0.017).

Regional gamma diversity (Figure S3A) was 6,146 OTUs across all 53 rarefied samples, with a mean diversity of 518 OTUs per lake. Species accumulation curves approached a plateau at approximately 25 lakes (Figure S3A), indicating that the sampling design adequately captured the regional bacterioplankton diversity pool, a conclusion further supported by a mean Good’s coverage of 99.65% across all samples. Whittaker’s multiplicative beta diversity was 11.86, indicating that the regional OTU pool is approximately 12 times more diverse than the average individual lake. This high degree of community turnover, with each lake harboring on average approximately 8.4% of the total regional OTU pool, highlights substantial spatial heterogeneity in bacterioplankton composition across Swiss alpine lakes.

Seasonal variation in community composition was assessed in one site using repeated sampling of Lac Bleu (Arolla), where the Bray-Curtis dissimilarity (BC) between summer and winter samples (BC = 0.983) exceeded the spatial dissimilarity between two summer samples collected at different sites of the same lake (BC = 0.623, Figure S4). The winter sample (LBW) harbored 16 of the 23 core OTUs compared to only 4–8 in summer samples, suggesting a marked reorganization of the bacterioplankton community between seasons that warrants further investigation in the future.

### 3.3 Bacterioplankton beta diversity and environmental drivers

At the class level, communities were dominated by *Bacteroidia* (mean relative abundance 24.6%), *Gammaproteobacteria* (22.8%), *Alphaproteobacteria* (21.5%) and *Actinobacteria* (16.7%), with large variation among lakes (e.g. *Actinobacteria* 0–68%; Figure 4). None of these classes was significantly correlated with latitude after correction for multiple testing (Spearman, all adjusted p > 0.19). Lakes sharing the same weathering group or geochemical cluster did not form visually coherent blocks in the latitude-ordered heatmap, confirming that community variation is continuous rather than discretely structured.

**Figure 4.**
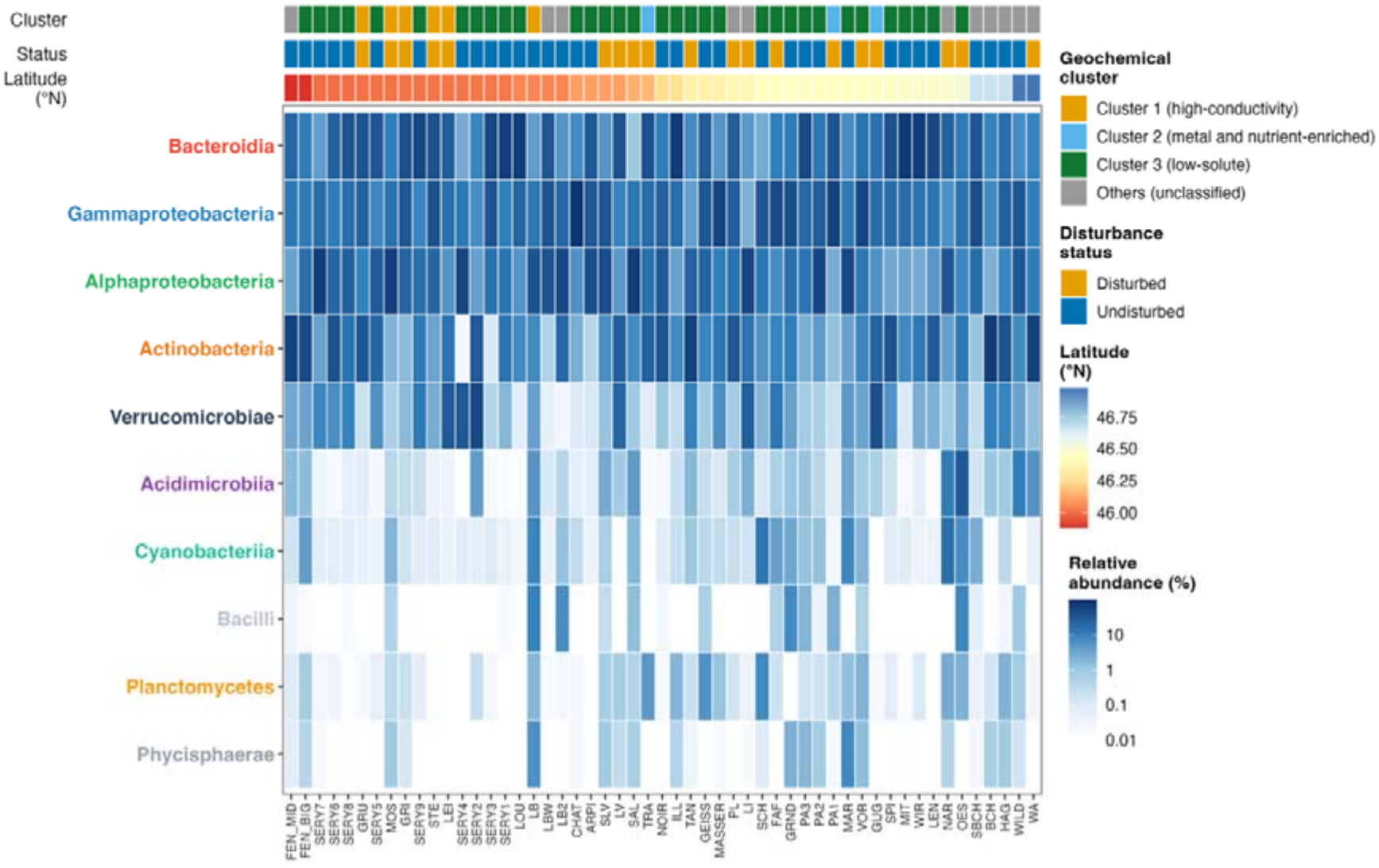
Composition of dominant bacterioplankton classes across the studied lakes. Heatmap showing the relative abundance (%) of the 10 most abundant bacterial classes for each lake. Lakes are ordered from left to right by increasing latitude (south to north). Annotation bars indicate weathering group (top), geochemical cluster (middle), and latitude gradient (bottom; red = low latitude, blue = high latitude). Relative abundances are shown on a log10 scale (white = absent or near zero; dark blue = high abundance).

Non-metric multidimensional scaling (NMDS stress = 0.25; Figure 5) revealed substantial overlap among geochemical clusters and weathering groups, in consistence with high community turnover across the lake network (Whittaker beta = 11.86). Gaillardet weathering group was the strongest single predictor of bacterioplankton community composition (PERMANOVA R²=0.132, p=0.0001; Figure 5A), explaining more variance than any spatial or chemical variable tested independently. Latitude (R²=0.055, p=0.0003), temperature (R²=0.057, p=0.0001), longitude (R²=0.048, p=0.0009), and altitude (R²=0.036, p=0.030) were also significant. Conversely, geochemical cluster membership (R²=0.060, p=0.078) and disturbance status (R²=0.029, p=0.170) were non-significant. Among individual chemistry variables, calcium, sodium, conductivity, potassium, magnesium, and sulfur each explained significant independent variance (R²=0.036–0.043, all p<0.05), the mafic weathering tracer ions that also correlated with Shannon diversity (section 3.2). Iron, aluminium, phosphorus, and manganese were non-significant. Catchment morphometric variables and bioclimatic variables (WorldClim BIO4, BIO15, BIO12) were non-significant after accounting for spatial variables, the latter being strongly collinear with latitude and longitude (Spearman r=−0.64 to −0.71).

**Figure 5.**
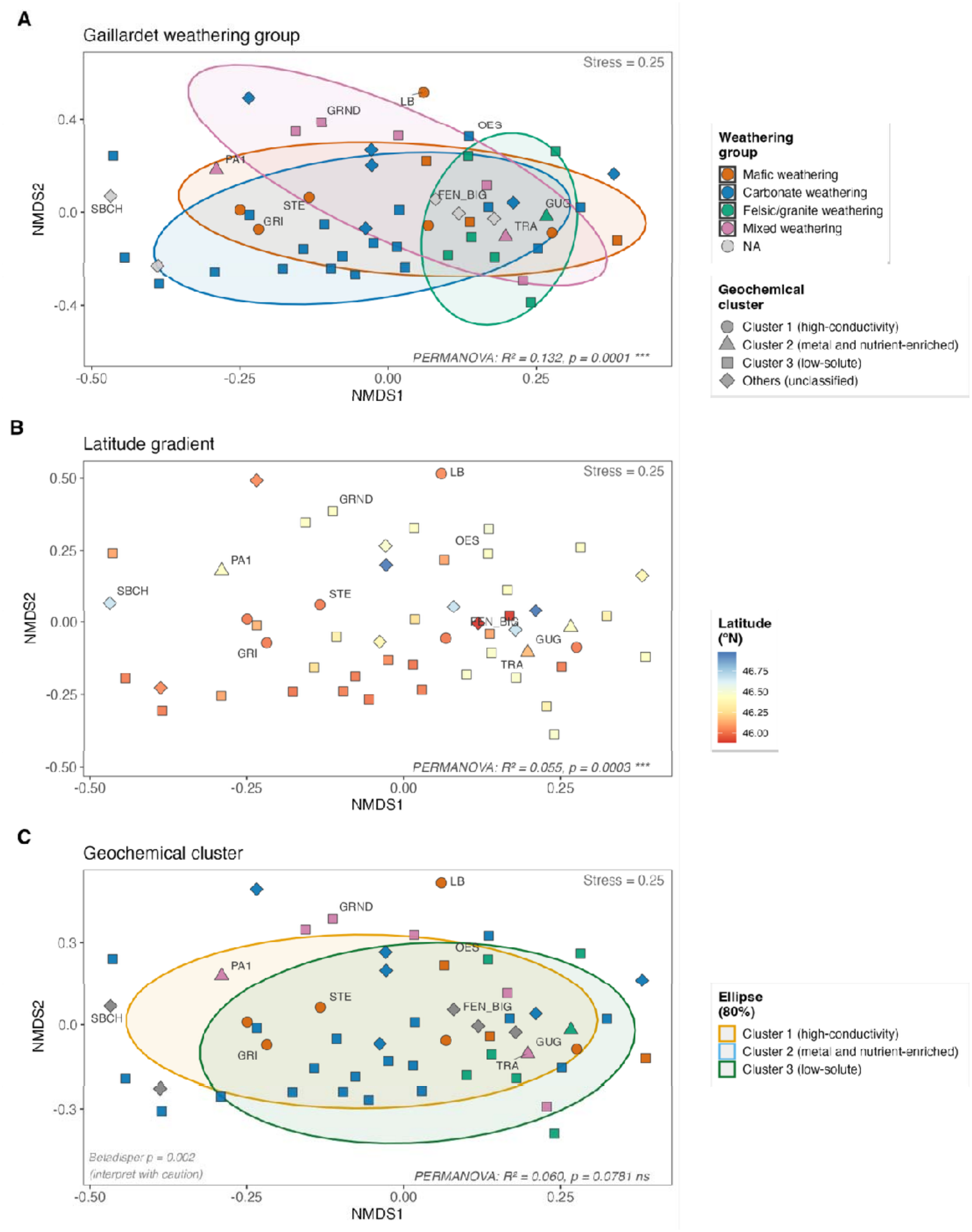
Non-metric multidimensional scaling (NMDS) ordination of bacterioplankton community composition across 53 samples based on Bray-Curtis dissimilarity (stress = 0.25). (A) Samples colored by Gaillardet weathering group; shaded ellipses represent 80% confidence regions (PERMANOVA, R² = 0.132, p = 0.0001). (B) Samples colored by latitude (PERMANOVA, R² = 0.055, p = 0.0003). (C) Points as in A, with 80% confidence ellipses for geochemical clusters 1 and 3 (PERMANOVA, R² = 0.060, p = 0.078). Point shape indicates geochemical cluster. PERMANOVA statistics were calculated on the 41 lakes with complete data.

Sequential PERMANOVA models showed that spatial variables explained 14.6% of community variance (Model 1), chemistry 25.5% (Model 2), and together 37.6% (Model 3) (Table S2). The full model, which added weathering group, geochemical cluster and disturbance status to the spatial and chemical variables, explained 52.2% of community variance (adjusted R² = 13.0%), leaving about 87% unexplained. Variation partitioning confirmed largely independent spatial and chemical effects (pure spatial=4.0%, pure chemistry=5.8%, shared=1.1%). In the full sequential model, significant independent predictors were latitude, temperature, altitude, lake surface area, potassium and weathering group. Sampling date (DOY) was significant alone (R²=0.051, p=0.0007) and remained significant after accounting for temperature (R²=0.043, p=0.003), but it was not associated with cluster membership (Kruskal-Wallis p=0.41). Geographic distance showed a weak but significant relationship with community dissimilarity (simple Mantel r=0.171, p=0.001), which remained after controlling for water chemistry (partial Mantel r=0.159, p=0.001). Distance-based redundancy analysis confirmed latitude and temperature as the primary constrained axes of community variation, with altitude and lake area as secondary predictors (Figure S5).

### 3.4 Core and accessory microbiome composition and drivers

A total of 23 OTUs were identified as universal core members of the Swiss alpine lake bacterioplankton (Figure 6). The core community did not change when we varied how abundant a taxon had to be to count as “present”: all 13 core genera were still found in at least 65% of lakes at every abundance threshold tested (0.01-1.59%). It did change when we varied how many lakes a taxon had to occur in; the core shrank from 82 OTUs at a 50% cut-off to just 2 OTUs at 85%. The 23 universal core OTUs spanned 13 genera across five bacterial classes: Actinobacteria (4 OTUs), Alphaproteobacteria (9 OTUs), Gammaproteobacteria (6 OTUs), Bacteroidia (3 OTUs), and Gemmatimonadetes (1 OTU; Figure 6). The most prevalent core OTUs were a member of the hgcI clade (*Actinobacteria*; prevalence 88.7%, mean relative abundance 4.7%) and one of the *Polaromonas* genus (Gammaproteobacteria; 88.7%), followed by two *Polynucleobacter* and one *Sphingorhabdus* OTUs (all 83.0%). The hgcI clade was represented by four OTUs (prevalence 66–89%, mean relative abundance 0.6–4.7%), making it the most represented lineage in the core microbiome by OTU count. Other core genera included *Sphingomonas* (2 OTUs, prevalence 77.4%), *Brevundimonas* (2 OTUs, 66–76%), *Polymorphobacter* (2 OTUs, 74–76%), *Pseudarcicella* (2 OTUs, 70–72%), *Rhodoferax* (2 OTUs, 68–72%), *GKS98 freshwater group* (77.4%), *Novosphingobium* (75.5%), *Gemmatimonas* (71.7%), and *Flavobacterium* (67.9%).

**Figure 6.**
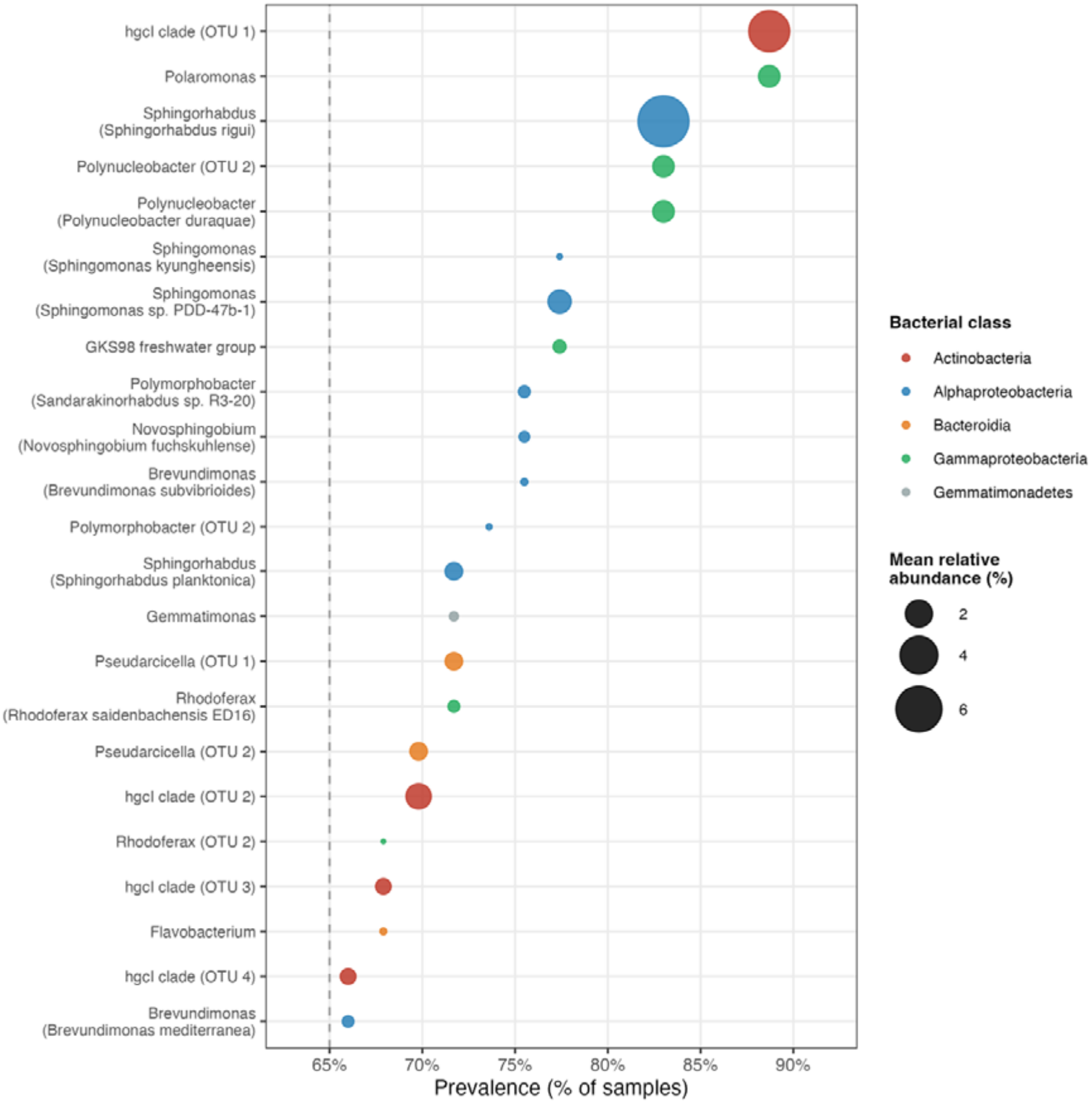
Core microbiome of the studied Swiss alpine lakes. Core microbiome defined as bacterial taxa detected in at least 65% of samples. The x-axis shows the prevalence of each taxon (% of samples in which it was detected), and bubble size represents its mean relative abundance (%). Bubble colors indicate bacterial class. Taxa are reported at the genus level when possible, with operational taxonomic units (OTUs) shown where genus-level assignment was not possible. The dashed vertical line indicates the 65% prevalence threshold used to define the core microbiome.

A hierarchical partioning of all 6,146 OTUs revealed that the vast majority of bacterioplankton diversity is assembled in response to factors not included in the present study: 5,545 OTUs (90.2%) showed no consistent association with any grouping variable and were classified as accessory (Figure 7A). Beyond the universal core, 556 OTUs (9.1%) formed cluster-specific persistent communities, consistently present within at least one geochemical cluster but not universally, while 22 OTUs (0.4%) formed weathering-specific cores consistently associated with Gaillardet weathering groups. The cluster-specific persistent community was different among clusters: Cluster 2 (metal/nutrient-enriched, n=3 lakes) harbored the largest exclusive core with 372 OTUs, dominated by members of the *Rhodoferax* (43 OTUs), *Limnohabitans* (34 OTUs), hgcI clade (25 OTUs), and *Polynucleobacter* (16 OTUs) genera (Table S3). Cluster 1 (high-conductivity, n=6 lakes) harboured 100 exclusive core OTUs, dominated by members of the *Limnohabitans* (7 OTUs), *Emticicia* (4 OTUs), *Flavobacterium (5 OTUs)*, and *Luteolibacter* (4 OTUs) genera. Cluster 3 (low-solute, n=33 lakes) harbored only 1 exclusive core OTU. The core of Cluster 1 (182 OTUs, excluding the universal core) was larger than that of random six-lake groups (median 52–59 OTUs; p ≤ 0.003), whereas the core of Cluster 2 (454 OTUs) exceeded that of random three-lake groups (median 148–177 OTUs) only marginally (p = 0.03–0.04). The small core of Cluster 3 (6 OTUs) is what random groups of 33 lakes also give (median 4 OTUs). The weathering-specific persistent community was small (22 OTUs total), with felsic weathering lakes showing the largest exclusive core (13 OTUs), followed by carbonate (5 OTUs), mixed (3 OTUs), and mafic (1 OTU).

**Figure 7.**
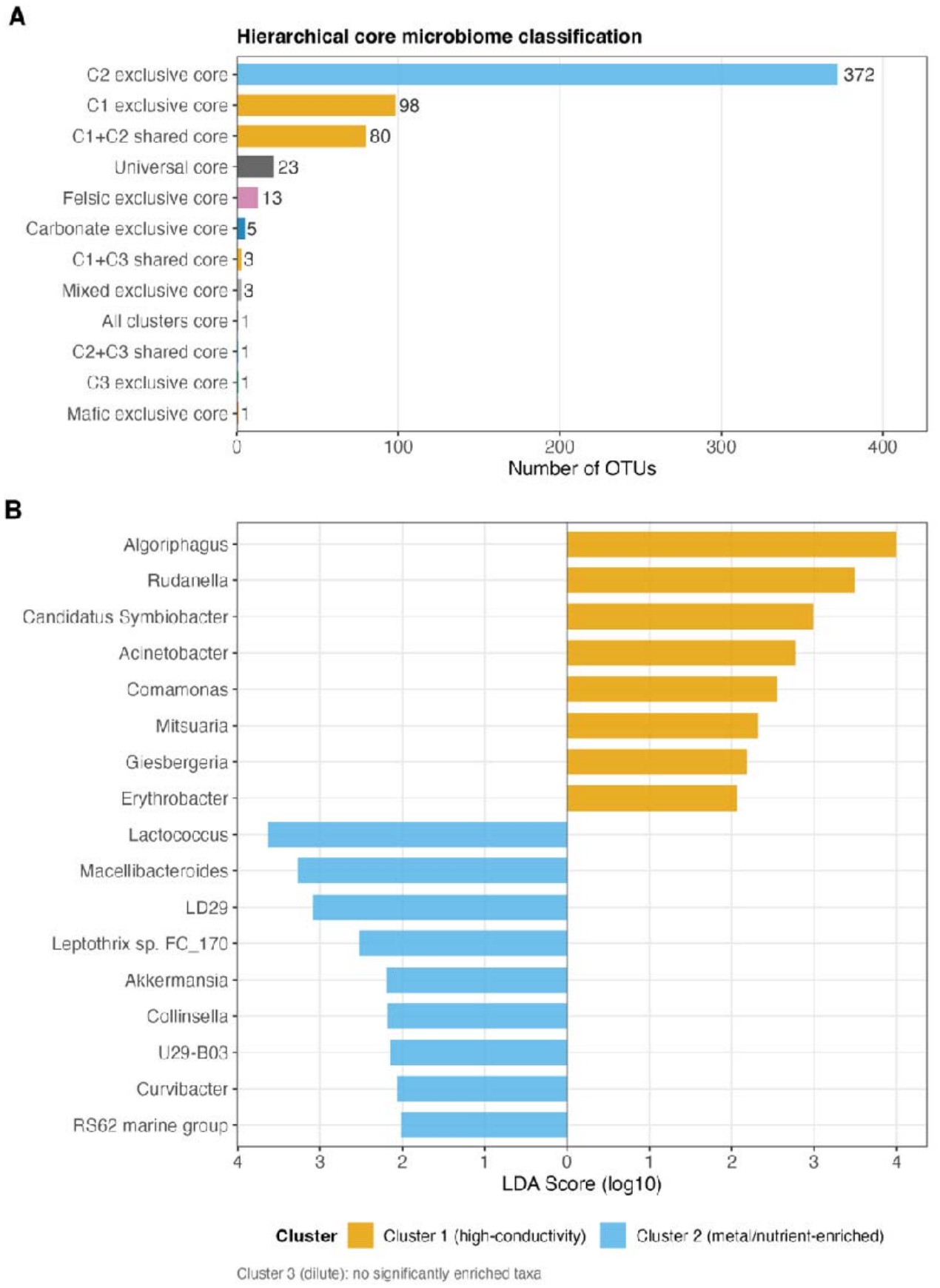
Accessory microbiome structure and ecological differentiation. (A) Hierarchical classification of the 6,146 OTUs: universal core (n = 23, 0.4%), cluster-specific core (n = 556, 9.1%), weathering-specific core (n = 22, 0.4%) and accessory (n = 5,545, 90.2%). Bars show the number of core OTUs per class; two Cluster 1-only core OTUs are also universal and are counted once, in the universal core. (B) Differentially enriched genera between geochemical clusters (LEfSe, LDA ≥ 2.0, adjusted p < 0.05); Cluster 1 is enriched in mineral-weathering specialists and iron-cycling bacteria, Cluster 2 in fecal indicators and organic matter degraders; no enrichment detected in Cluster 3.

LEfSe analysis was performed on all genera to identify taxa differentially enriched among geochemical clusters. The high-conductivity cluster (Cluster 1) was significantly enriched in 25 genera (adjusted p < 0.05), eight of them with an LDA score ≥ 2.0 (Figure 7B), including *Algoriphagus* (LDA = 4.0), *Rudanella* (LDA = 3.5), *Candidatus Symbiobacter* (LDA = 3.0), *Comamonas* (LDA = 2.6) and *Erythrobacter* (LDA = 2.1).

The metal and nutrient-enriched cluster (Cluster 2) showed the highest number of significantly enriched genera (52 at adjusted p < 0.05; 9 with LDA ≥ 2.0; Figure 7B). The top discriminating genera in Cluster 2 included taxa characteristic of sewage-impacted and organically enriched environments (Figure S6): *Lactococcus* (LDA = 3.6), commonly detected in wastewater and dairy effluents, and *Macellibacteroides* (LDA = 3.3), typically associated with anaerobic organic-rich environments. The iron-oxidizing genus *Leptothrix* sp. FC 170 (LDA = 2.5) was also enriched. Notably, the sewage associated genera (*Lactococcus*, *Tolumonas*, *Macellibacteroides*, *Bacteroides*) were exclusive to Petit Aletsch 1 (Figure S6), the only lake with direct sanitary infrastructure in its immediate vicinity and were absent from Tracouet and Guggisee. Because Cluster 2 comprises only three lakes, these enrichments largely reflect this single lake. Three genera were shared across all three Cluster 2 lakes: *Leptothrix* (0.18–0.47% of reads), *Rhodoferax* (0.23–13.1%) and *Limnohabitans* (3.8–26.5%). *Leptothrix* is an iron oxidiser, *Rhodoferax* includes facultative anaerobes capable of iron reduction, and *Limnohabitans* is a copiotrophic heterotroph. Their co-occurrence is compatible with iron cycling and organic carbon inputs in these lakes, but these data cannot show whether the taxa respond to, or contribute to, the elevated dissolved iron; low oxygen availability, for example from heterotrophic degradation of organic carbon, could also raise dissolved iron. No genera were significantly enriched in Cluster 3 at any LDA threshold tested.

Three-fraction analysis (full community, core microbiome and accessory microbiome) revealed contrasting structuring across community fractions. The universal core was most strongly structured by catchment weathering group (R²=0.197, p=0.0004), latitude (R²=0.118) and temperature (R²=0.116). The accessory microbiome showed stronger geochemical structuring: weathering group (R²=0.109, p=0.0002), geochemical cluster (R²=0.066, p=0.006), and disturbance status (R²=0.036, p=0.010), and a distance-decay signal (Mantel r=0.097, p=0.014).

### 3.5 Predicted functional profiles

Predicted ecological functions were inferred to assess whether taxonomic differences among geochemical clusters and weathering groups were reflected in functional composition (Figure 8). Aerobic chemoheterotrophy dominated the universal core (71.7%) and was substantially more prevalent than in the full community (55.3%).

**Figure 8.**
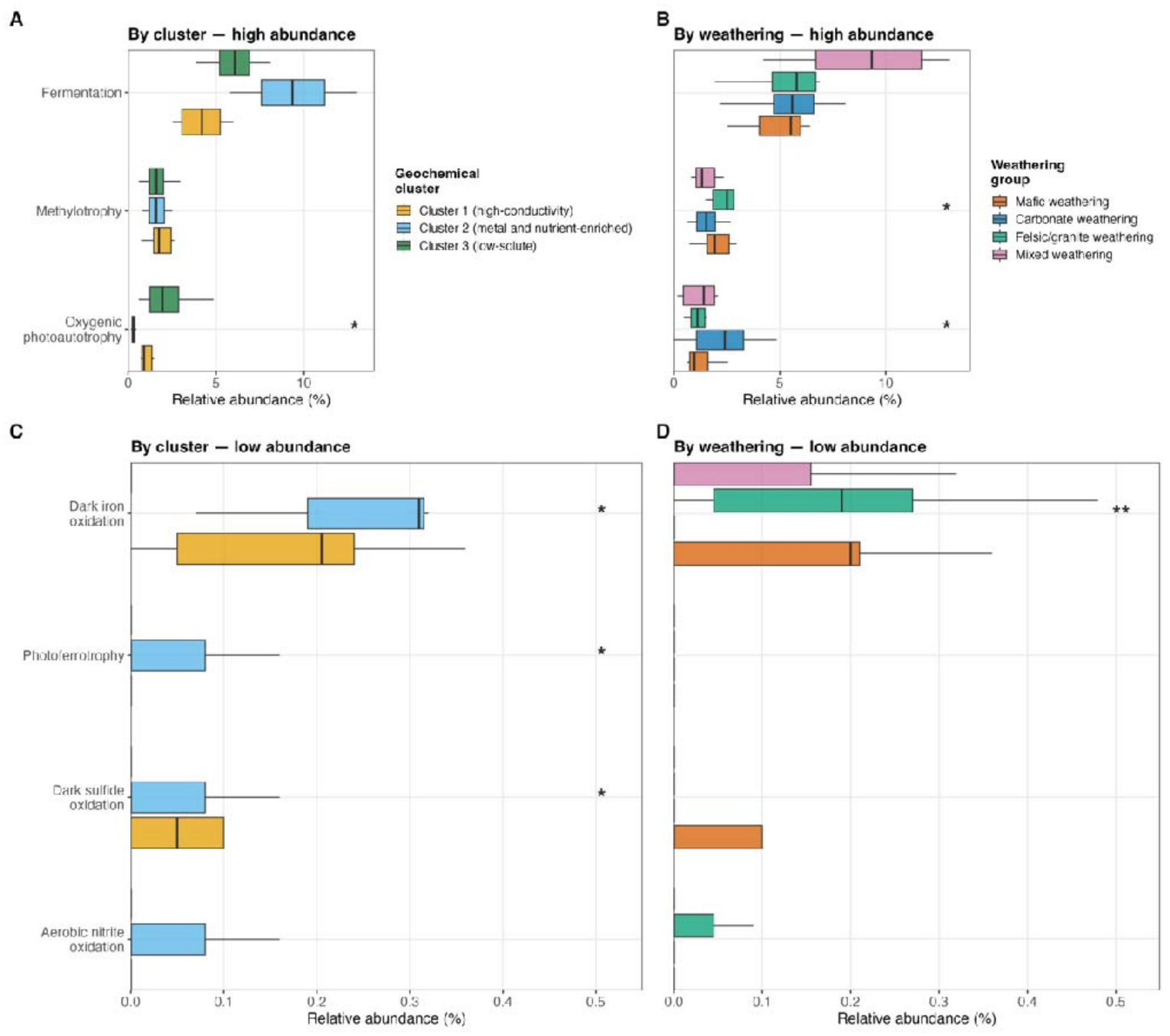
Predicted functional profiles of bacterioplankton communities across geochemical clusters and weathering groups. Relative abundance of twelve functional categories predicted by FAPROTAX, shown for high-abundance functions (panels A–B, scale 0–14%) and low-abundance functions (panels C–D, scale 0–0.55%). Left panels show distributions by geochemical cluster (C1 = high-conductivity, n=6; C2 = metal/nutrient-enriched, n=3; C3 = low-solute, n=33); right panels by catchment weathering group. Asterisks indicate significant differences (Kruskal-Wallis; * p < 0.05, ** p < 0.01); non-significant functions are included for completeness. Cluster-level p-values are Benjamini–Hochberg adjusted across the eleven functions analysed; weathering-group p-values are unadjusted.

Among the eleven functional groups analyzed (photosynthetic cyanobacteria were identical to oxygenic photoautotrophy and are not counted separately), five differed at uncorrected p < 0.05, and four of these remained significant after Benjamini–Hochberg correction (Kruskal-Wallis; Figure 8A, 8C). Fermentation was highest in Cluster 2 (mean relative abundance 9.39%) relative to Cluster 3 (6.48%) and Cluster 1 (4.19%; p = 0.027; adjusted p = 0.060). Oxygenic photoautotrophy was markedly suppressed in Cluster 2 (mean 0.31%) relative to Cluster 1 (1.21%) and Cluster 3 (2.09%; p = 0.003). Among the low abundance functions, dark iron oxidation was highest in Cluster 2 (0.233%) and Cluster 1 (0.17%) relative to Cluster 3 (0.06%; p = 0.008). Dark sulfide oxidation was elevated in Cluster 1 (0.095%) and Cluster 2 (0.053%) relative to Cluster 3 (0.003%; p = 0.002). Photoferrotrophy was detectable only in Cluster 2 (0.053%) and Cluster 1 (0.017%; p = 0.012). Dissimilatory iron reduction, dissimilatory sulfate reduction, aerobic ammonia oxidation, aerobic nitrite oxidation, denitrification, and methylotrophy did not differ significantly among clusters (all p > 0.08).

Three functional groups differed significantly by Gaillardet weathering group among the 48 classified samples (Kruskal-Wallis, uncorrected p < 0.05; Figure 8B, 8D). The capacity for dark iron oxidation was most prevalent in felsic lakes (0.186%) and mafic lakes (0.137%), and lowest in carbonate lakes (0.020%; p = 0.004; Benjamini–Hochberg adjusted p = 0.043). Methylotrophy was highest in felsic lakes (2.65%) and lowest in mixed (1.49%) and carbonate lakes (1.54%; p = 0.026), and oxygenic photoautotrophy was highest in carbonate lakes (2.25%) and lowest in felsic lakes (1.10%; p = 0.033), but neither remained significant after correction (adjusted p = 0.099). The other functions did not differ significantly among weathering groups (all p ≥ 0.064). Predicted dark iron oxidation differed significantly among geochemical clusters and weathering groups (Kruskal-Wallis, uncorrected p = 0.008 and p = 0.004; Benjamini–Hochberg adjusted p = 0.029 and p = 0.043), in line with the enrichment of the iron oxidizer *Leptothrix* in Cluster 2. Because FAPROTAX infers function from taxonomy, this supports the taxonomic pattern but is not independent evidence of iron-oxidizing activity.

## 4. Discussion

### 4.1 Catchment weathering as a driver of bacterioplankton community composition

The results obtained in this study show that catchment weathering group was the strongest single predictor of bacterioplankton community composition, explaining more variance than any individual water chemistry variable or spatial predictor tested. This finding is consistent with literature showing that catchment characteristics mediate the chemical environment experienced by aquatic microbial communities^62,63^. The ionic variables most strongly associated with community composition (calcium, sodium, potassium, magnesium, and sulfur), are precisely those elevated in mafic and mixed weathering catchments, suggesting that the weathering type in the studied catchments is mechanistically linked to the concentrations of these major ions. Similarly, trace element concentrations have previously been shown to explain the most variability in stream bacterioplankton community composition^64^. In parallel, we found that Shannon diversity was significantly higher in mafic weathering lake catchments (Kruskal-Wallis p=0.011), and positive correlations between Shannon diversity and mafic weathering tracer ions (Na, K, Mg, S). These results match previous observations from other freshwater systems showing that resource enrichment can reduce the competitive dominance of oligotrophic specialists and increase community Shannon diversity^65^.

The near-absence of weathering-specific exclusive core OTUs (22 OTUs, 0.4% of total diversity), despite the strong PERMANOVA signal (R²=0.132, p=0.0001), suggests that catchment weathering regime structures community composition primarily through shifts in the relative abundance of widespread taxa rather than through the consistent presence of lithology-specific indicator genera.

### 4.2 Geographic and climatic drivers: latitude, temperature, and distance

Beyond the geochemical clusters, geographic and climatic variables were also associated with community composition. Latitude and temperature were the strongest of these when tested individually (PERMANOVA R² = 0.055 and 0.057; adjusted R² = 0.031 and 0.033; both p ≤ 0.0003) and both remained significant in the sequential model, consistent with published studies of lake bacterioplankton across latitudinal gradients^66,67^. Because lakes were sampled across two campaigns spanning several months, part of the temperature and latitudinal signal may reflect seasonal differences in sampling date rather than lake properties alone. Variation partitioning showed that spatial and chemical variables explain largely independent fractions of community variance (pure spatial = 4.0%, pure chemistry = 5.8%, shared = 1.1%), meaning that lakes with similar chemistry do not tend to be geographically close, and vice versa. The two types of predictors therefore capture different aspects of community variation rather than reflecting the same gradient.

The universal core community was structured by catchment weathering group (R²=0.197), latitude (R²=0.118) and temperature (R²=0.116). This suggests that the relative abundances of cosmopolitan core taxa (namely hgcI clade, *Sphingorhabdus*, *Polaromonas*, *Polynucleobacter*) track latitudinal gradients (which may be climatic but also lithological), in agreement with the broad geographic distribution and environmental tolerance documented for freshwater core bacterioplankton^2,68,69^. Distance-decay was weak but significant in the full community (r=0.171) and similar in the core (r=0.176) and accessory (r=0.097) fractions.

After controlling for water chemistry, geographic distance remained a significant predictor of community dissimilarity (partial Mantel r=0.159, p=0.001), suggesting that spatially structured processes (potentially including dispersal limitation, unmeasured local environmental gradients, or shared colonisation history) contribute independently to community assembly alongside geochemical filtering^70,71^.

### 4.3 Metal and nutrient enrichment as a community filter

The metal and nutrient-enriched cluster (Cluster 2) harbored the largest cluster-specific persistent community (372 exclusive core OTUs); however, small groups share more OTUs by chance and this core only marginally exceeded that of random three-lake groups (Results 3.4), so enrichment with Fe, Mn and P may act as a community filter in these lakes, but this inference is limited by the small number of lakes. The three lakes share elevated dissolved Fe (mean concentration of 88.6 µM in Cluster 2 vs 0.9 µM in Cluster 1 and 1.8 µM in Cluster 3) and P concentrations but differ in possible disturbance pathways: Petit Aletsch 1 (PA1) may receive sewage influence from a tourist sanitary infrastructure at the proximity of the lake, while Tracouet and Guggisee are impacted by ski resort operations and occasional influence of cattle runoff. Fe and Al concentrations were low in most lakes, many of them close to the detection limit of the ICP-OES, and should be interpreted with caution.

Genera associated with sewage or fecal contamination (*e.g. Bacteroides*) were essentially exclusive to PA1, with near-zero abundance in Tracouet and Guggisee (Figure S6)^72,73^. The taxa shared across all three Cluster 2 lakes, and therefore contributing to the large cluster-specific persistent community, included potential iron- and manganese-cycling bacteria (*Leptothrix*, always below 0.5% relative abundance) and the more abundant *Rhodoferax* and *Limnohabitans* (the latter a copiotrophic heterotroph), compatible with metal and organic enrichment, rather than direct fecal contamination, shaping the community in Cluster 2, although we cannot exclude that low oxygen availability (for example from heterotrophic degradation of organic carbon) contributes to the elevated dissolved iron. Because *Leptothrix* is rare and *Rhodoferax* and *Limnohabitans* also occur in other lakes, these taxa are shared members rather than specific indicators of the cluster^61,74,75^. This distinction is ecologically important as the persistent community of Cluster 2 may reflect a response to elevated dissolved metals and organic carbon inputs, while fecal contamination at PA1 adds a site-specific enrichment of enteric bacteria that does not generalize across the cluster members.

Notably, the naturally iron-rich ophiolitic lakes of Cluster 1, which share mafic bedrock with some Cluster 2 catchments, showed mean dissolved iron concentrations of only 0.9 µM, suggesting that shared lithology alone does not account for the extreme metal loading observed in Cluster 2. Possible explanations include anthropogenic input, localized sulfide or mineralization, or other unmeasured catchment-specific processes, which we did not directly investigate here^76^. This comparison highlights that the geochemical convergence of these three lakes around elevated Fe, Mn, and P may select a large and consistent characteristic persistent community. Predicted dark iron oxidation (Kruskal-Wallis p = 0.008), dark sulfide oxidation (p = 0.002) and photoferrotrophy (p = 0.012) differed among geochemical clusters (uncorrected for multiple testing), with the highest values in the two metal-influenced clusters (Clusters 1 and 2) relative to Cluster 3. Because FAPROTAX infers function from taxonomy, this is consistent with, but not independent evidence for, an enhanced presence of chemolithoautotrophic bacteria under elevated dissolved metal concentrations^77^. The suppression of photosynthetic cyanobacteria in Cluster 2 (mean 0.31% vs 2.09% in Cluster 3; p=0.003) is more difficult to interpret. At the lake surface, light attenuation is unlikely to explain it ^78^, and elevated phosphorus would be expected to favor phototrophs, so the pattern may instead reflect competitive or community-level interactions not captured by the present dataset.

### 4.4 Community organization: universal core, cluster-specific persistent community, and accessory microbiome

The universal core comprised only 23 of 6,146 OTUs (0.4%) but accounted for 24.7% of reads on average. Together with the cluster- and weathering-specific core fractions, the core accounted for 66.1% of reads (range 29.7–97.1% across samples). The universal core spanned five classes: *Alphaproteobacteria* (9 OTUs, 10.8% of reads), *Actinobacteria* (4 OTUs, 7.7%), *Gammaproteobacteria* (6 OTUs, 4.4%), *Bacteroidia* (3 OTUs, 1.6%) and *Gemmatimonadetes* (1 OTU, 0.2%). The *Actinobacteria* OTUs belong to the hgcI clade, which, together with *Polynucleobacter*, is among the most widespread and abundant freshwater bacteria worldwide^2^. *Verrucomicrobiae* were also abundant (6.4% of reads) but contributed no universal core OTU, being spread over 166 OTUs, none of which was widespread enough to meet the core threshold.

The hierarchical classification of the bacterioplankton community into universal core (23 OTUs, 0.4%), cluster-specific persistent community (556 OTUs, 9.1%), weathering-specific core (22 OTUs, 0.4%), and truly accessory (5,545 OTUs, 90.2%) reveals that deterministic and stochastic processes may operate simultaneously but on different fractions of bacterioplankton diversity^79,80^. The universal core taxa dominated by hgcI clade, *Sphingorhabdus*, *Polaromonas*, and *Polynucleobacter*, represent the stable heterotrophic group of Swiss alpine lake bacterioplankton, present in at least 65% of all lakes regardless of geochemical context, geographic position, or disturbance status. These genera are well-documented cosmopolitan freshwater, and their functional profile, dominated by aerobic chemoheterotrophy (71.7%) with no predicted iron, sulfur, or photoautotrophic functions, is consistent with generalist oligotrophic lifestyles adapted to a wide range of freshwater conditions.

The number of cluster-specific persistent OTUs differed among lake types: the three metal-enriched lakes (Cluster 2) harbored 372 exclusive persistent OTUs, the six ophiolitic lakes (Cluster 1) harbored 100, and the 33 low-solute lakes (Cluster 3) harbored essentially none (1 OTU). Because the prevalence rule makes cores larger in small groups, only the Cluster 1 core was clearly larger than expected for its number of lakes. This pattern is consistent with strong or unusual geochemical conditions selecting for a consistent characteristic community in the ophiolitic lakes, but the small core of Cluster 3 (6 OTUs) is what random groups of 33 lakes also give, so it does not indicate weaker selection in dilute lakes. We cannot exclude the influence of unmeasured variables^81,82^.

### 4.5 Functional profiles

The predicted functional profiles revealed both cluster-specific and weathering-group-specific patterns of biogeochemical function. The predicted functional profile of all lake types was dominated by aerobic chemoheterotrophy (55–72% of predicted functional abundance), consistent with the prevalence of streamlined, oligotrophic heterotrophs adapted to low concentrations of dissolved organic carbon in high-elevation lakes^10,62,83^. Predicted dark iron oxidation (Kruskal-Wallis p = 0.008), dark sulfide oxidation (p = 0.002) and photoferrotrophy (p = 0.012) differed among geochemical clusters, with the highest values in Clusters 1 and 2 relative to Cluster 3, whereas photosynthetic cyanobacteria were lowest in Cluster 2 (p = 0.003). Among weathering groups, dark iron oxidation was highest in felsic (0.186%) and mafic lakes (0.137%) and lowest in carbonate lakes (0.020%; p = 0.004), and methylotrophy was highest in felsic lakes (2.65%; p = 0.026, uncorrected for multiple testing), suggesting that lithological context shapes predicted function as well as composition^84^. Together, these functional patterns indicate that catchment weathering regime and anthropogenic land use change influence not only bacterioplankton community composition but also predicted biogeochemical cycling, with iron and sulfur cycling capacities enriched in mineralized and disturbed lakes.

### 4.6 Conclusion and implications

This work demonstrates that catchment weathering regime is a primary organizing force for bacterioplankton communities across the studied Swiss alpine lakes, outperforming individual water chemistry variables and spatial predictors. A universal core of 23 cosmopolitan taxa, a geochemically structured persistent community that was clearly larger than expected only in the high-conductivity lakes, and a large fraction of taxa with no consistent association with any measured variable, reveals that deterministic and unconstrained assembly processes operate simultaneously on different fractions of bacterioplankton diversity. The cluster-specific persistent community provides a promising foundation for biomonitoring: e.g. fecal indicator genera signal direct sewage contamination at one individual site. Full-community sequencing is recommended for monitoring applications, as the disturbance signal is distributed across hundreds of lower-abundance OTUs rather than concentrated in dominant taxa. In conclusion, our results contribute to shed light on how the geology of a catchment leaves a measurable imprint on the microbial life of the lake within it; a finding with implications for both the biogeography of freshwater microorganisms and the development of microbial indicators for alpine freshwater management.

## Acknowledgements

This work was supported by the CLIMACT Starting Grant 2021 (project 2000LAKES: alpine research and citizen science toward the microbial conservation of high-mountain lakes in Switzerland), a joint funding initiative of the École Polytechnique Fédérale de Lausanne (EPFL) and the University of Lausanne (UNIL) through the Center for Climate Impact and Action (CLIMACT). A special thank you to Michael Kimber and Nina Toelke for assistance with sampling.

## Data availability

The raw 16S rRNA gene amplicon sequences generated in this study are being deposited in the European Nucleotide Archive (ENA) under study accession PRJEB131136 and will be made public upon publication. The closed-reference OTU table, the taxonomy table, the sample metadata, and the R scripts are available on Zenodo (https://doi.org/10.5281/zenodo.24461371). Water chemistry data for all lakes are provided in Table S1.

## References

1. Cotner, J. B. & Biddanda, B. A. Small Players, Large Role: Microbial Influence on Biogeochemical Processes in Pelagic Aquatic Ecosystems. Ecosystems 5, 105–121 (2002).

2. Newton, R. J., Jones, S. E., Eiler, A., McMahon, K. D. & Bertilsson, S. A Guide to the Natural History of Freshwater Lake Bacteria. Microbiol. Mol. Biol. Rev. https://doi.org/10.1128/mmbr.00028-10 (2011) doi:10.1128/mmbr.00028-10.

3. Hinder, B., Baur, I., Hanselmann, K. & Schanz, F. Microbial food web in an oligotrophic high mountain lake (Jöri Lake III, Switzerland). J. Limnol. 58, 162 (1999).

4. Felip, M., Bartumeus, F., Halac, S. & Catalan, J. Microbial plankton assemblages, composition and biomass, during two ice-free periods in a deep high mountain lake (Estany Redó, Pyrenees). J. Limnol. 58, 193 (1999).

5. Dory, F. et al. Summer dynamics drive the microbial response to carbon and nutrient additions in a high_altitude lake. Limnol. Oceanogr. 67, 1142–1156 (2022).

6. Catalan, J. et al. High mountain lakes: Extreme habitats and witnesses of environmental changes. Limnetica 25, 551–584 (2006).

7. Ma, F. et al. Development of Microbial Indicators in Ecological Systems. Int. J. Environ. Res. Public. Health 19, (2022).

8. Cavicchioli, R. et al. Scientists’ warning to humanity: microorganisms and climate change. Nat. Rev. Microbiol. 17, 569–586 (2019).

9. Adhikari, N. P., Adhikari, S., Liu, X., Shen, L. & Gu, Z. Bacterial Diversity in Alpine Lakes: A Review from the Third Pole Region. J. Earth Sci. 30, 387–396 (2019).

10. Vincent, K., Holland-Moritz, H., Solon, A. J., Gendron, E. M. S. & Schmidt, S. K. Crossing Treeline: Bacterioplankton Communities of Alpine and Subalpine Rocky Mountain Lakes. Front. Microbiol. Volume 12-2021, (2022).

11. Peter, H. & Sommaruga, R. Shifts in diversity and function of lake bacterial communities upon glacier retreat. ISME J. 10, 1545–1554 (2016).

12. Garner, R. E. et al. A genome catalogue of lake bacterial diversity and its drivers at continental scale. Nat. Microbiol. 8, 1920–1934 (2023).

13. Wang, Y. et al. Temporal dynamics and potential driving mechanisms of bacterioplankton communities in lake ecosystems: Insights from water diversion events. J. Hydrol. 660, 133335 (2025).

14. Williamson, C. E. et al. Climate change-induced increases in precipitation are reducing the potential for solar ultraviolet radiation to inactivate pathogens in surface waters. https://doi.org/10.1038/s41598-017-13392-2 doi:10.1038/s41598-017-13392-2.

15. Moser, K. A. et al. Mountain lakes: Eyes on global environmental change. Glob. Planet. Change 178, 77–95 (2019).

16. Meisch, C., Schirpke, U., Huber, L., Rüdisser, J. & Tappeiner, U. Assessing Freshwater Provision and Consumption in the Alpine Space Applying the Ecosystem Service Concept. Sustainability 11, (2019).

17. Mende, D. R., Boeuf, D. & DeLong, E. F. Persistent Core Populations Shape the Microbiome Throughout the Water Column in the North Pacific Subtropical Gyre. Front. Microbiol. 10, 2273 (2019).

18. Shade, A. & Handelsman, J. Beyond the Venn diagram: the hunt for a core microbiome. Environ. Microbiol. 14, 4–12 (2012).

19. Turnbaugh, P. J. & Gordon, J. I. The core gut microbiome, energy balance and obesity. J. Physiol. 587, 4153–4158 (2009).

20. Zhang, B. et al. Drivers and spatial variations in the concentrations and limitations of carbon, nitrogen, and phosphorus in global alpine lakes. J. Environ. Manage. 376, 124524 (2025).

21. Thompson, R., Kamenik, C. & Schmidt, R. Ultra-sensitive Alpine lakes and climate change. J. Limnol. 64, 139 (2005).

22. Kleinteich, J., Hanselmann, K., Hildebrand, F., Kappler, A. & Zarfl, C. Glacier melt-down changes habitat characteristics and unique microbial community composition and physiology in alpine lake sediments. FEMS Microbiol. Ecol. 98, fiac075 (2022).

23. Gaillardet, J., Dupré, B., Louvat, P. & Allègre, C. J. Global silicate weathering and CO2 consumption rates deduced from the chemistry of large rivers. Chem. Geol. 159, 3–30 (1999).

24. Adrienne Grêt-Regamey, Sibyl Hanna Brunner, & Felix Kienast. Mountain Ecosystem Services: Who Cares? Mt. Res. Dev. 32, (2012).

25. Schirpke, U. & Ebner, M. Exposure to global change pressures and potential impacts on ecosystem services of mountain lakes in the European Alps. J. Environ. Manage. 318, 115606 (2022).

26. Pickering, C. M., Harrington, J. & Worboys, G. Environmental Impacts of Tourism on the Australian Alps Protected Areas: Judgments of Protected Area Managers. Mt. Res. Dev. 23, 247–254 (2003).

27. Kangas, K., Vuori, K. M., Määttä-Juntunen, H., & Siikamäki, P. Impacts of ski resorts on water quality of boreal lakes: A case study in northern Finland. Boreal Environ. Res. 17(3–4), 313, (2012).

28. Tiberti, R., Rogora, M., Tartari, G. & Callieri, C. Ecological impact of transhumance on the trophic state of alpine lakes in Gran Paradiso National Park. Knowl. Manag. Aquat. Ecosyst. 05 (2014) doi:10.1051/kmae/2014030.

29. Finger, D. et al. Effects of alpine hydropower operations on primary production in a downstream lake. Aquat. Sci. 69, 240–256 (2007).

30. Tiberti, R., Von Hardenberg, A. & Bogliani, G. Ecological impact of introduced fish in high altitude lakes: a case of study from the European Alps. Hydrobiologia 724, 1–19 (2014).

31. Eby, L., Roach, W., Crowder, L. & Stanford, J. Effects of stocking-up freshwater food webs. Trends Ecol. Evol. 21, 576–584 (2006).

32. Machate, O., Schmeller, D. S., Schulze, T. & Brack, W. Review: mountain lakes as freshwater resources at risk from chemical pollution. Environ. Sci. Eur. 35, 3 (2023).

33. Pastorino, P. et al. The old and the new on threats to high-mountain lakes in the Alps: A comprehensive examination with future research directions. Ecol. Indic. 160, 111812 (2024).

34. Starkweather, P. L. Zooplankton community structure of high elevation lakes: Biogeographic and predator-prey interactions. SIL Proc. 1922-2010 24, 513–517 (1990).

35. Gobiet, A. et al. 21st century climate change in the European Alps—A review. Sci. Total Environ. 493, 1138–1151 (2014).

36. Pepin, N. C. et al. Climate Changes and Their Elevational Patterns in the Mountains of the World. Rev. Geophys. 60, e2020RG000730 (2022).

37. Matiu, M. et al. Observed snow depth trends in the European Alps: 1971 to 2019. The Cryosphere 15, 1343–1382 (2021).

38. Sommer, C. et al. Rapid glacier retreat and downwasting throughout the European Alps in the early 21st century. Nat. Commun. 11, (2020).

39. Noetzli, J. et al. Enhanced warming of European mountain permafrost in the early 21st century. Nat. Commun. 15, 10508 (2024).

40. Mölg, N. et al. Inventory and evolution of glacial lakes since the Little Ice Age: lessons from the case of Switzerland. Earth Surf. Process. Landf. https://doi.org/10.1002/ESP.5193 (2021) doi:10.1002/ESP.5193.

41. Bolger, A. M., Lohse, M. & Usadel, B. Trimmomatic: a flexible trimmer for Illumina sequence data. Bioinformatics 30, 2114–2120 (2014).

42. Quast, C. et al. The SILVA ribosomal RNA gene database project: improved data processing and web-based tools. Nucleic Acids Res. 41, D590–D596 (2012).

43. Li, H. & Durbin, R. Fast and accurate short read alignment with Burrows–Wheeler transform. Bioinformatics 25, 1754–1760 (2009).

44. R Core Team. R: A Language and Environment for Statistical Computing. (R Foundation for Statistical Computing, Vienna, Austria, 2013).

45. R Core Team. R: A language and environment for statistical computing (R foundation for statistical computing, Vienna, 2012). *URL* Http Www R-Proj. Org (2015).

46. Wickham, H. et al. Welcome to the Tidyverse. J. Open Source Softw. 4, 1686 (2019).

47. Kassambara, A. & Mundt, F. factoextra: Extract and Visualize the Results of Multivariate Data Analyses. 1.0.7 10.32614/CRAN.package.factoextra (2016).

48. Maechler, M., Rousseeuw, P., Struyf, A., Hubert, M. & K, H. Cluster: Cluster Analysis Basics and Extensions (R Package Version 2.1.1). (2021).

49. Wei, T. & Simko, V. R Package ‘Corrplot’: Visualization of a Correlation Matrix. (2024).

50. Wickham, H., François, R., Henry, L., Müller, K. & Vaughan, D. Dplyr: A Grammar of Data Manipulation. (2026).

51. Rousseeuw, P. J. Silhouettes: A graphical aid to the interpretation and validation of cluster analysis. J. Comput. Appl. Math. 20, 53–65 (1987).

52. Ward, J. H. Hierarchical Grouping to Optimize an Objective Function. J. Am. Stat. Assoc. 58, 236–244 (1963).

53. Fick, S. E. & Hijmans, R. J. WorldClim 2: new 1-km spatial resolution climate surfaces for global land areas. Int. J. Climatol. 37, 4302–4315 (2017).

54. Hollister, J. W., et al. jhollist/elevatr: CRAN Release v0.99.0. Zenodo 10.5281/ZENODO.8335450 (2023).

55. McMurdie, P. J. & Holmes, S. phyloseq: An R Package for Reproducible Interactive Analysis and Graphics of Microbiome Census Data. PLoS ONE 8, e61217 (2013).

56. Wickham, H. Ggplot2: Elegant Graphics for Data Analysis. (Springer-Verlag New York, 2016).

57. Liu, C., Cui, Y., Li, X. & Yao, M. microeco: An R package for data mining in microbial community ecology. FEMS Microbiol. Ecol. 97, fiaa255 (2021).

58. Lahti, L. & Shetty, S. microbiome R package. https://doi.org/10.18129/B9.bioc.microbiome (2017) doi:10.18129/B9.bioc.microbiome.

59. Fox, J. & Weisberg, S. An R Companion to Applied Regression. (Sage, Thousand Oaks CA, 2019).

60. Louca, S., Parfrey, L. W. & Doebeli, M. Decoupling function and taxonomy in the global ocean microbiome. Science 353, (2016).

61. Emerson, D. & Weiss, J. V. Bacterial Iron Oxidation in Circumneutral Freshwater Habitats: Findings from the Field and the Laboratory. Geomicrobiol. J. 21, 405–414 (2004).

62. Sadro, S., Nelson, C. E. & Melack, J. M. The Influence of Landscape Position and Catchment Characteristics on Aquatic Biogeochemistry in High-Elevation Lake-Chains. Ecosystems 15, 363–386 (2012).

63. Hrivnáková, K., Kopáček, J. & Hreško, J. Catchment Controls of the Hydrochemistry of High-Altitude Lakes in the High Tatra Mountains (Slovakia). Water 18, 1743 (2026).

64. Jones, E. F. et al. Stream Microbial Community Structured by Trace Elements, Headwater Dispersal, and Large Reservoirs in Sub-Alpine and Urban Ecosystems. Front. Microbiol. 11, 491425 (2020).

65. Newton, R. J. & McLellan, S. L. A unique assemblage of cosmopolitan freshwater bacteria and higher community diversity differentiate an urbanized estuary from oligotrophic Lake Michigan. Front. Microbiol. 6, (2015).

66. Porcel, S. et al. How Do Environmental and Spatial Factors Influence Beta Diversity and Composition of Abundant and Rare Bacterioplankton Communities in Lakes From the Patagonian Plateaus? Freshw. Biol. 70, e70047 (2025).

67. Romina Schiaffino, M., et al. Bacterial community structure in a latitudinal gradient of lakes: the roles of spatial versus environmental factors: Factors shaping bacterioplankton community structure. Freshw. Biol. 56, 1973–1991 (2011).

68. Glöckner, F. O. et al. Comparative 16S rRNA Analysis of Lake Bacterioplankton Reveals Globally Distributed Phylogenetic Clusters Including an Abundant Group of Actinobacteria. Appl. Environ. Microbiol. 66, 5053–5065 (2000).

69. Hahn, M. W., Koll, U., Jezberová, J. & Camacho, A. Global phylogeography of pelagic *P olynucleobacter* bacteria: Restricted geographic distribution of subgroups, isolation by distance and influence of climate. Environ. Microbiol. 17, 829–840 (2015).

70. Hanson, C. A., Fuhrman, J. A., Horner-Devine, M. C. & Martiny, J. B. H. Beyond biogeographic patterns: processes shaping the microbial landscape. Nat. Rev. Microbiol. 10, 497–506 (2012).

71. Martiny, J. B. H. et al. Microbial biogeography: putting microorganisms on the map. Nat. Rev. Microbiol. 4, 102–12 (2006).

72. Bernhard, A. E. & Field, K. G. Identification of Nonpoint Sources of Fecal Pollution in Coastal Waters by Using Host-Specific 16S Ribosomal DNA Genetic Markers from Fecal Anaerobes. Appl. Environ. Microbiol. 66, 1587–1594 (2000).

73. Jabari, L. et al. Macellibacteroides fermentans gen. nov., sp. nov., a member of the family Porphyromonadaceae isolated from an upflow anaerobic filter treating abattoir wastewaters. Int. J. Syst. Evol. Microbiol. 62, 2522–2527 (2012).

74. Kasalický, V., Jezbera, J., Hahn, M. W. & Šimek, K. The Diversity of the Limnohabitans Genus, an Important Group of Freshwater Bacterioplankton, by Characterization of 35 Isolated Strains. PLoS ONE 8, e58209 (2013).

75. Salcher, M. M., Pernthaler, J. & Posch, T. Spatiotemporal distribution and activity patterns of bacteria from three phylogenetic groups in an oligomesotrophic lake. Limnol. Oceanogr. 55, 846–856 (2010).

76. Gassama, N., Curie, F., Vanhooydonck, P., Bourrain, X. & Widory, D. Determining the Regional Geochemical Background for Dissolved Trace Metals and Metalloids in Stream Waters: Protocol, Results and Limitations—The Upper Loire River Basin (France). Water 13, 1845 (2021).

77. Berg, J. S. et al. Microbial diversity involved in iron and cryptic sulfur cycling in the ferruginous, low-sulfate waters of Lake Pavin. PLOS ONE 14, e0212787 (2019).

78. Thrane, J.-E., Hessen, D. O. & Andersen, T. The Absorption of Light in Lakes: Negative Impact of Dissolved Organic Carbon on Primary Productivity. Ecosystems 17, 1040–1052 (2014).

79. Aguilar, P. & Sommaruga, R. The balance between deterministic and stochastic processes in structuring lake bacterioplankton community over time. Mol. Ecol. 29, 3117–3130 (2020).

80. Shu, W., Wang, P., Zhang, H., Ding, M. & Wu, B. Seasonal and spatial distribution and assembly processes of bacterioplankton communities in a subtropical urban river. FEMS Microbiol. Ecol. 96, fiaa154 (2020).

81. Langenheder, S. & Székely, A. J. Species sorting and neutral processes are both important during the initial assembly of bacterial communities. ISME J. 5, 1086–1094 (2011).

82. Székely, A. J. & Langenheder, S. The importance of species sorting differs between habitat generalists and specialists in bacterial communities. FEMS Microbiol. Ecol. 87, 102–112 (2014).

83. Dory, F. et al. Algal- and soil-derived dissolved organic matter shapes bacteria-phytoplankton interactions in a high-altitude lake. Freshw. Biol. 69, 509–526 (2024).

84. Sonnleitner, R., Redl, B. & Schinner, F. Microbial Mobilization of Major and Trace Elements from Catchment Rock Samples of a High Mountain Lake in the European Alps. Arct. Antarct. Alp. Res. 43, 465–473 (2011).

