## Supplementary_material for "Biogeography and environmental drivers of bacterioplankton communities across Swiss alpine lakes"

*Corresponding author: [anna.carratala@epfl.ch](mailto:anna.carratala@epfl.ch)

**Contents**

Figure S1. Correlation matrix

Figure S2. Silhouette widths of the geochemical clusters

Figure S3. Alpha diversity

Figure S4. Lac Bleu comparisons

Figure S5. dbRDA

Figure S6. Fecal indicator and metal-cycling bacteria

Table S1. Lake metadata and water chemistry (S1A: location, cluster, weathering group, bedrock, sequencing status; S1B: water chemistry and alpha diversity; phosphorus given as old value; *2026 value)

Table S2. PERMANOVA models

Table S3. Exclusive core genera of Cluster 2

**Figure S1.** **Correlation matrix of environmental variables measured in the studied lakes.** Pairwise correlations among environmental variables were calculated using Spearman’s rank correlation coefficient. Color intensity and hue indicate the strength and direction of correlations, with positive correlations shown in warmer colors and negative correlations in cooler colors.

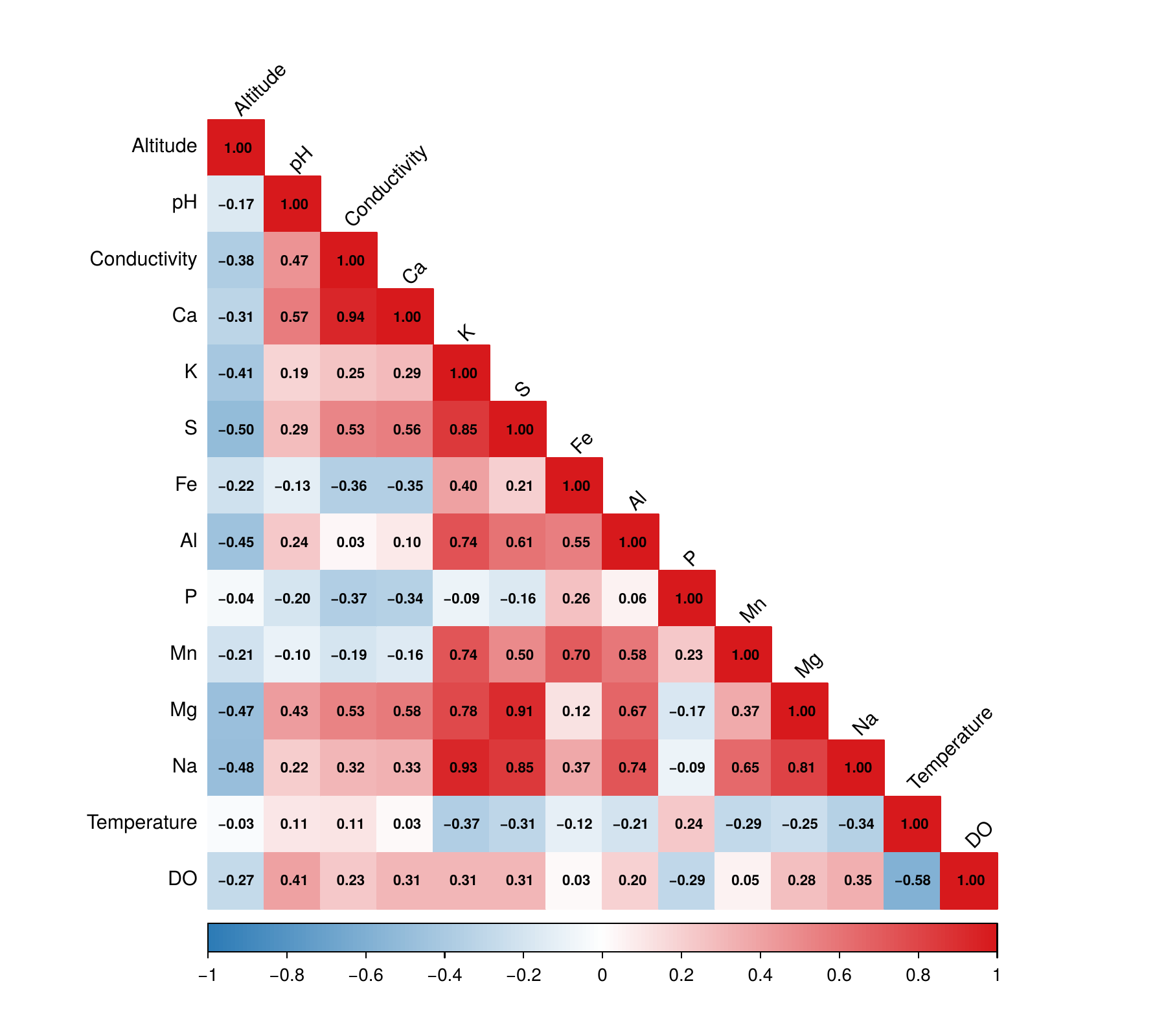

**Figure S2. Silhouette plot of individual lakes grouped by geochemical cluster.** Bars represent the silhouette width for each lake, ordered within clusters, with colors indicating Cluster 1 (yellow), Cluster 2 (blue), and Cluster 3 (green). The dashed line indicates the overall mean silhouette width, while the legend reports the mean silhouette width for each cluster.

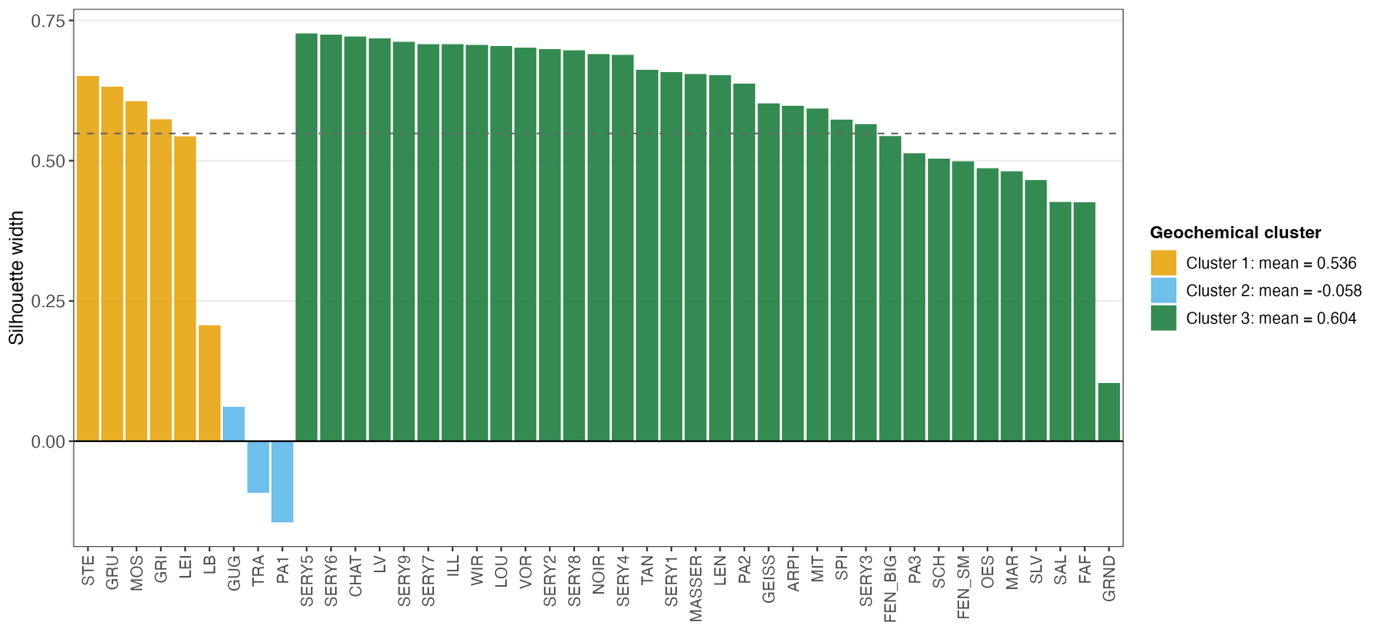

**Figure S3. Regional and alpha diversity of bacterioplankton across Swiss alpine lakes.** (A) Species accumulation curve showing cumulative OTU richness as a function of the number of lakes sampled (53 rarefied samples); the shaded band shows ± 1 SD across random permutations of sample order. The dashed line indicates total gamma diversity (γ = 6,146 OTUs); the dotted vertical line indicates the approximate plateau at ~25 lakes. (B) Chao1 richness and (C) Shannon diversity among geochemical clusters. (D) Shannon diversity among Gaillardet weathering groups (48 lakes with a weathering classification). Differences were tested with Kruskal-Wallis tests. Boxes show the median and interquartile range; points are individual lakes.

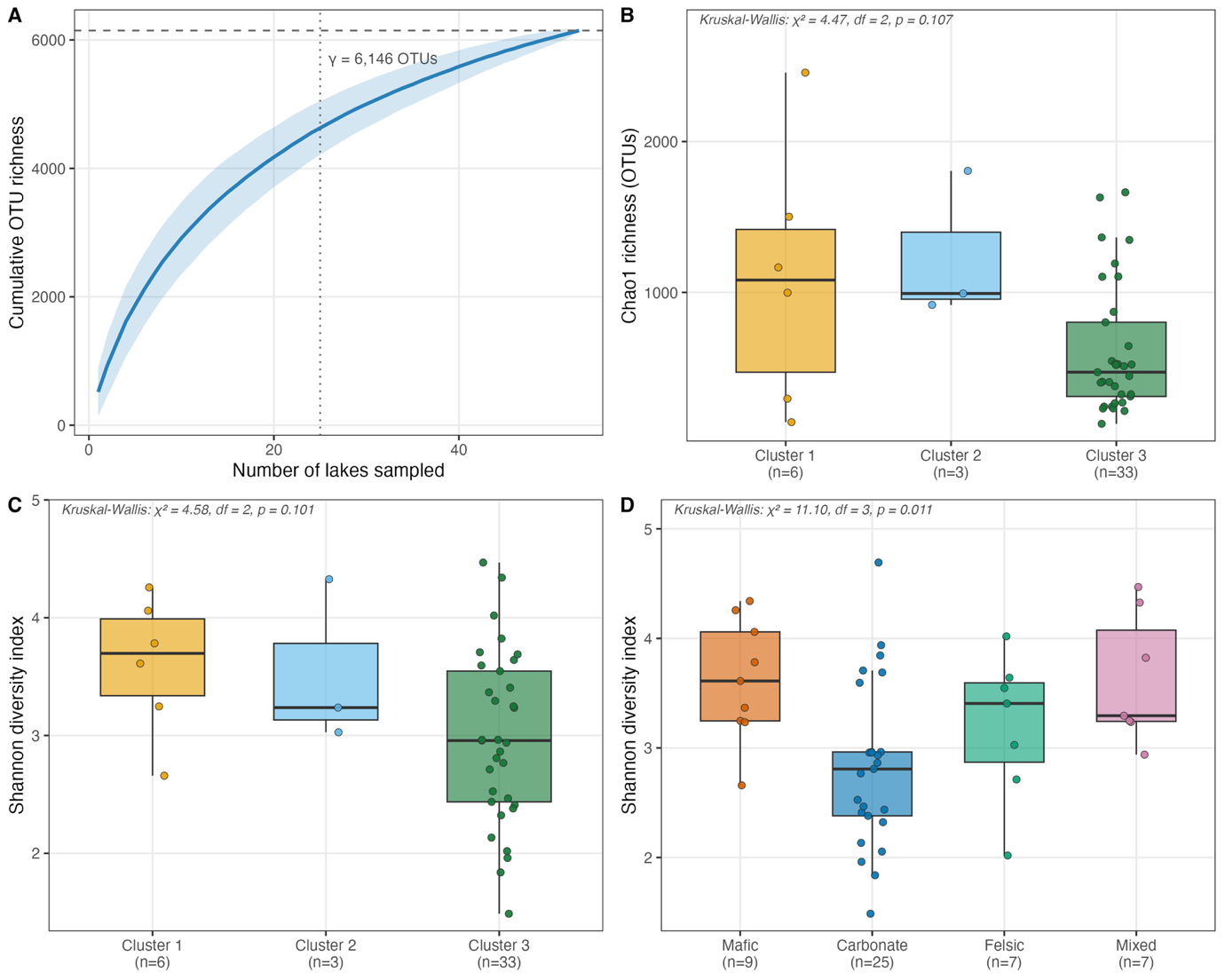

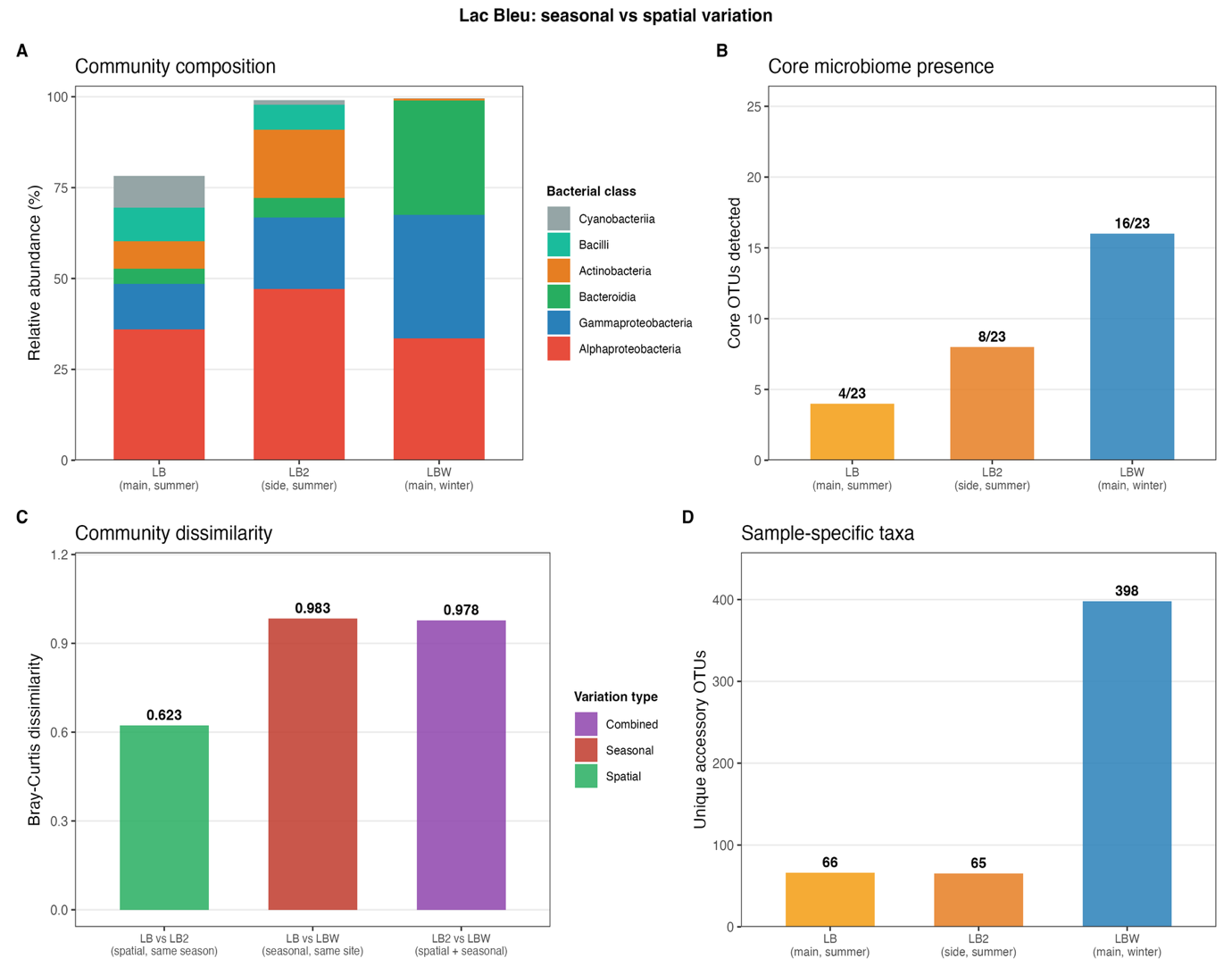
**Figure S4. Seasonal and spatial variation in the bacterioplankton community of Lac Bleu.** (A) Relative abundance of taxa shared among three samples collected from the lake main basin in summer (LB), the lake margin in summer (LB2), and the main basin in winter (LBW). (B) Number of core microbiome OTUs detected in each sample relative to the 23 core OTUs identified across all study lakes. (C) Pairwise Bray–Curtis dissimilarity comparing spatial variation within summer (LB vs. LB2), seasonal variation at the same location (LB vs. LBW), and combined spatial and seasonal variation (LB2 vs. LBW). (D) Number of sample-specific accessory OTUs unique to each sample. Seasonal differences exceeded spatial variation, with winter (LBW) exhibiting the fewest shared core taxa and the greatest number of unique accessory OTUs.

**Figure S5. Distance-based redundancy analysis (dbRDA) of bacterioplankton community composition constrained by environmental variables (n=41 lakes with complete chemistry data, excluding the Lac Bleu winter sample).** Points represent individual lakes colored by geochemical cluster and shaped by disturbance status. Bold black arrows indicate significant environmental predictors (Latitude, Temperature, Altitude, Lake area; p<0.05, 999 permutations); grey arrows indicate non-significant variables. dbRDA1 and dbRDA2 explain 7.2% and 5.2% of total variance respectively. Overall model: Adj. R²=0.109, F=1.41, p=0.001 (999 permutations).

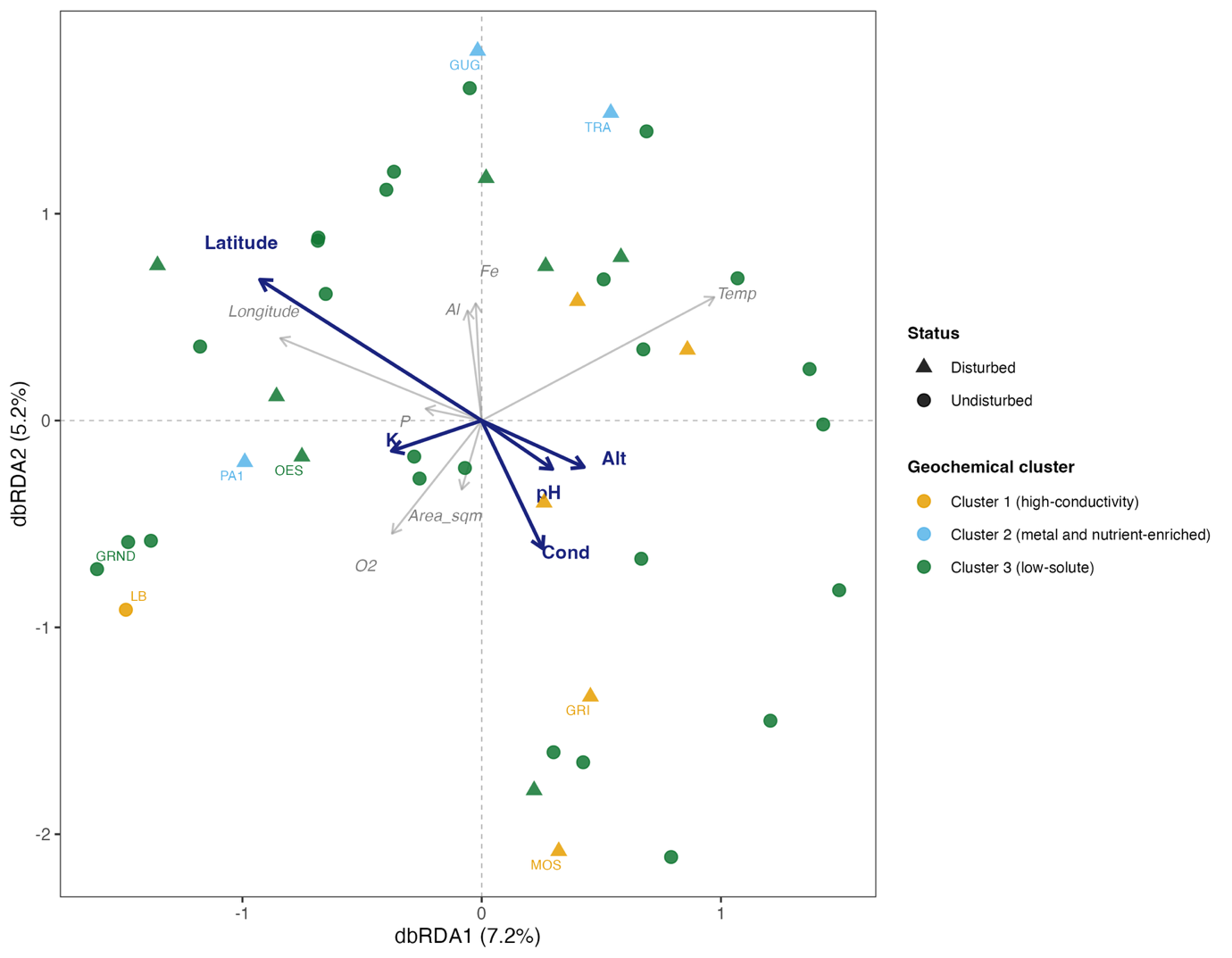

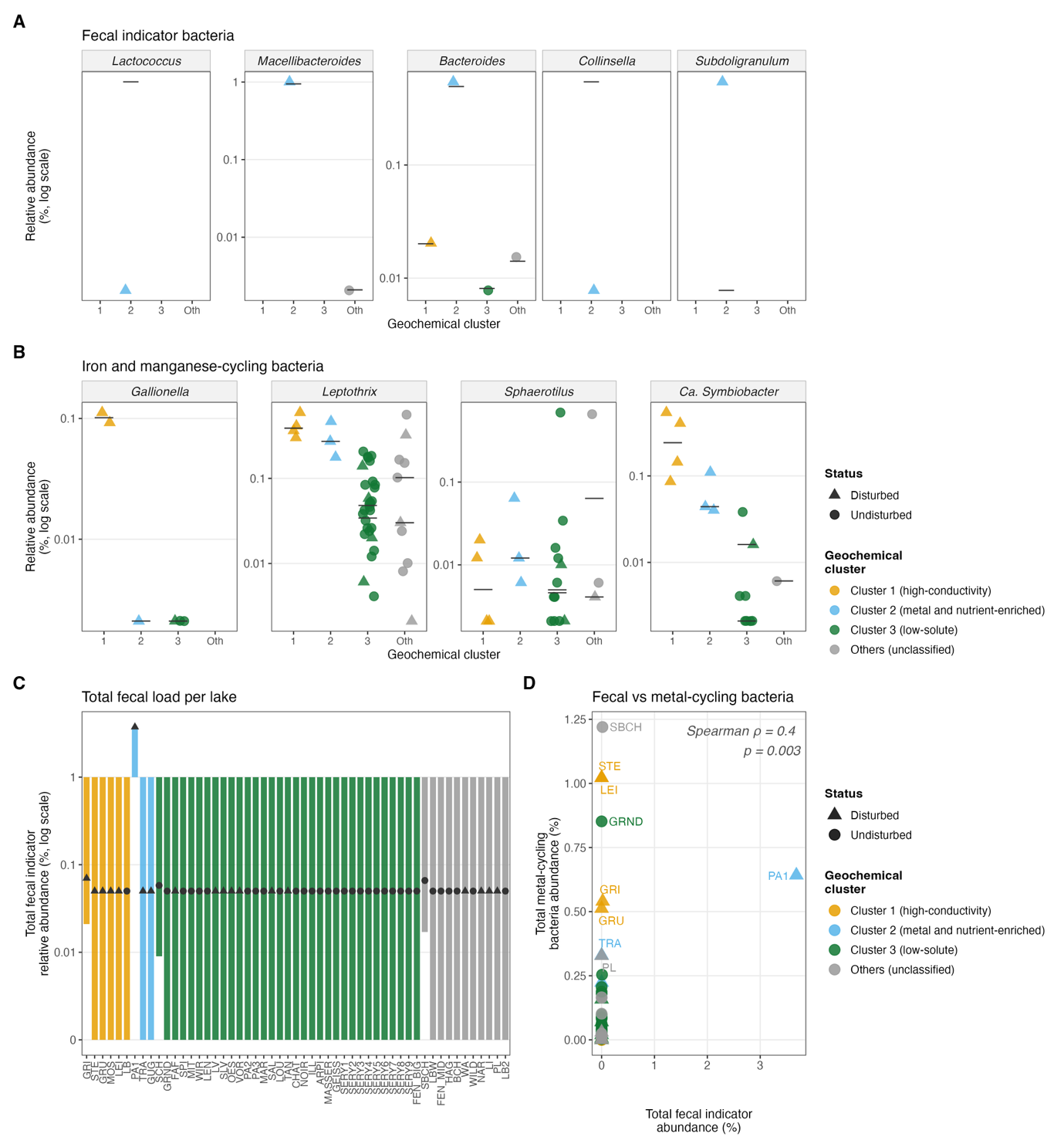
**Figure S6. Microbial indicators of anthropogenic disturbance in Swiss alpine lakes.** (A) Relative abundance (log scale) of five sewage associated indicator genera across geochemical clusters and disturbance categories. Points are colored by cluster and shaped by disturbance status. (B) Relative abundance (log scale) of four putative iron and manganese-cycling genera across clusters. (C) Total sewage associated indicator relative abundance (sum of five genera) per lake, ordered by cluster and decreasing fecal load. (D) Correlation between total sewage indicator abundance and total metal-cycling bacteria abundance across all lakes (Spearman's ρ, shown).

**Table S1.** Metadata of the 61 sampled lakes. (A) Location, sampling date, geochemical cluster (C1–C3; Others, not assigned to a cluster), weathering group (blank when not classified), dominant catchment bedrock and disturbance status; Seq., 16S rRNA gene sequencing obtained (59 lakes); Rar., included in analyses rarefied to 50,000 reads (53 lakes). (B) Water chemistry (pH; Cond, conductivity, µS/cm; Temp, °C; O2, dissolved oxygen, mg/L; Ca, K, Na, Mg, S, Fe, Al, Mn and P, µM) and alpha diversity (Chao1 richness and Shannon index, rarefied samples only). In the P column, the first value is from ICP-OES (2021–2022 samples); the value after the asterisk (*) is dissolved P (0.22 µm filtered) measured photometrically (ammonium-molybdate blue method; detection limit 0.06 µM, quantification limit 0.23 µM; <0.06, below the detection limit) in samples collected and analysed in 2026, matched to the lakes by sampling coordinates. Blank cells, not measured.

**(A) Sites and classification**

| **Acronym** | **Lake** | **Region** | **Lat (°N)** | **Lon (°E)** | **Alt (m)** | **Date** | **Cluster** | **Weathering** | **Bedrock** | **Status** | **Seq.** | **Rar.** |
| --- | --- | --- | --- | --- | --- | --- | --- | --- | --- | --- | --- | --- |
| STE | Stellisee | Zermatt | 46.0138 | 7.8005 | 2538 | 02.09.21 | C1 | Mafic | Carbonate | Disturbed | Yes | Yes |
| GRI | Grindjesee | Zermatt | 46.0115 | 7.7913 | 2334 | 02.09.21 | C1 | Mafic | Carbonate | Disturbed | Yes | Yes |
| GRU | Grünsee | Zermatt | 46.0056 | 7.7857 | 2303 | 02.09.21 | C1 | Mafic | Siliciclastic | Disturbed | Yes | Yes |
| MOS | Mossjesee | Zermatt | 46.0104 | 7.7797 | 2139 | 02.09.21 | C1 | Mafic | Carbonate | Disturbed | Yes | Yes |
| LEI | Leisee | Zermatt | 46.0152 | 7.7726 | 2232 | 02.09.21 | C1 | Mafic | Carbonate | Disturbed | Yes | Yes |
| TRA | Tracouet | Nendaz | 46.1601 | 7.2839 | 2171 | 12.09.21 | C2 | Mixed | Siliciclastic | Disturbed | Yes | Yes |
| GRND | Grundsee | Lötschental | 46.4371 | 7.8751 | 1842 | 17.09.21 | C3 | Mixed | Felsic | Undisturbed | Yes | Yes |
| GUG | Guggisee | Lötschental | 46.4447 | 7.8813 | 2007 | 17.09.21 | C2 | Felsic | Felsic | Disturbed | Yes | Yes |
| FAF | Faflersee | Lötschental | 46.4354 | 7.8548 | 1796 | 17.09.21 | C3 | Mafic | Felsic | Disturbed | Yes | Yes |
| SCH | Schwarzsee | Lötschental | 46.4312 | 7.8354 | 1862 | 17.09.21 | C3 | Mixed | Felsic | Undisturbed | Yes | Yes |
| SPI | Spilsee | Bellwald | 46.4574 | 8.1686 | 2401 | 02.10.21 | C3 | Felsic | Felsic | Undisturbed | Yes | Yes |
| MIT | Mittelsee | Bellwald | 46.4607 | 8.1652 | 2551 | 02.10.21 | C3 | Felsic | Felsic | Undisturbed | Yes | Yes |
| WIR | Wirbulsee | Bellwald | 46.4633 | 8.1609 | 2658 | 02.10.21 | C3 | Felsic | Felsic | Undisturbed | Yes | Yes |
| LEN | Lengsee | Bellwald | 46.4663 | 8.1637 | 2707 | 02.10.21 | C3 | Felsic | Felsic | Undisturbed | Yes | Yes |
| LV | Lac des Vaux | Verbier | 46.1081 | 7.2720 | 2545 | 08.10.21 | C3 | Mafic | Felsic | Disturbed | Yes | Yes |
| SLV | Small Lac des Vaux | Verbier | 46.1052 | 7.2685 | 2544 | 08.10.21 | C3 | Mafic | Mafic | Disturbed | Yes | Yes |
| OES | Oeschinensee | Kandersteg | 46.4997 | 7.7291 | 1580 | 09.10.21 | C3 | Carbonate | Carbonate | Disturbed | Yes | Yes |
| VOR | Vordersee "Marjelen-Stausee" | Aletsch | 46.4416 | 8.1060 | 2360 | 15.10.21 | C3 | Felsic | Felsic | Disturbed | Yes | Yes |
| PA1 | Petit Aletsch 1 (PA1) | Aletsch | 46.4398 | 8.0993 | 2343 | 15.10.21 | C2 | Mixed | Felsic | Disturbed | Yes | Yes |
| PA2 | Petit Aletsch 2 (PA2) | Aletsch | 46.4394 | 8.1016 | 2346 | 15.10.21 | C3 | Felsic | Mafic | Undisturbed | Yes | Yes |
| PA3 | Petit Aletsch 3 (PA3) | Aletsch | 46.4393 | 8.0975 | 2331 | 15.10.21 | C3 | Mixed | Felsic | Undisturbed | Yes | Yes |
| MAR | Marjelensee | Aletsch | 46.4408 | 8.0920 | 2301 | 15.10.21 | C3 | Mixed | Felsic | Undisturbed | Yes | Yes |
| SAL | Lac de Salanfe | Dents de midi | 46.1424 | 6.9566 | 1908 | 19.10.21 | C3 | Carbonate | Carbonate | Disturbed | Yes | Yes |
| LB | Lac Bleu | Arolla | 46.0505 | 7.4801 | 2091 | 25.10.21 | C1 | Mafic | Mafic | Undisturbed | Yes | Yes |
| LBW | Lac Bleu winter | Arolla | 46.0505 | 7.4801 | 2091 | 12.02.21 | Others |  | Mafic | Undisturbed | Yes | Yes |
| LOU | Lac de Louvie | Fionnay | 46.0491 | 7.3083 | 2214 | 03.06.22 | C3 | Carbonate | Mafic | Undisturbed | Yes | Yes |
| TAN | Lac de Taney | Taney | 46.3463 | 6.8432 | 1409 | 15.06.22 | C3 | Carbonate | Carbonate | Disturbed | Yes | Yes |
| CHAT | Lac de Chateaupré | Grimentz | 46.1048 | 7.5808 | 2352 | 26.06.22 | C3 | Carbonate | Carbonate | Undisturbed | Yes | Yes |
| NOIR | Lac Noir | Chandolin | 46.2500 | 7.6318 | 2501 | 08.07.22 | C3 | Carbonate | Mafic | Undisturbed | Yes | Yes |
| ILL | Illsee | Chandolin | 46.2542 | 7.6310 | 2385 | 08.07.22 | C3 | Carbonate | Mafic | Undisturbed | Yes | Yes |
| ARPI | Lac Arpittetaz | Zinal | 46.1049 | 7.6444 | 2229 | 09.07.22 | C3 | Carbonate | Carbonate | Undisturbed | Yes | Yes |
| MASSER | Massersee | Binntal | 46.3551 | 8.2268 | 2119 | 03.08.22 | C3 | Mixed | Felsic | Undisturbed | Yes | Yes |
| GEISS | Geisspfadsee | Binntal | 46.3491 | 8.2536 | 2423 | 03.08.22 | C3 | Carbonate | Felsic | Undisturbed | Yes | Yes |
| SERY1 | Sery 1 | Petit Combin | 46.0215 | 7.2549 | 2483 | 10.08.22 | C3 | Carbonate | Siliciclastic | Undisturbed | Yes | Yes |
| SERY2 | Sery 2 (Goli des Otanes) | Petit Combin | 46.0187 | 7.2519 | 2551 | 10.08.22 | C3 | Carbonate | Siliciclastic | Undisturbed | Yes | Yes |
| SERY3 | Sery 3 (Goli de Rogneux) | Petit Combin | 46.0199 | 7.2435 | 2592 | 10.08.22 | C3 | Carbonate | Siliciclastic | Undisturbed | Yes | Yes |
| SERY4 | Sery 4 | Petit Combin | 46.0158 | 7.2405 | 2665 | 10.08.22 | C3 | Carbonate | Siliciclastic | Undisturbed | Yes | Yes |
| SERY5 | Sery 5 (Goli d'Aget) | Petit Combin | 46.0101 | 7.2461 | 2760 | 10.08.22 | C3 | Carbonate | Siliciclastic | Undisturbed | Yes | Yes |
| SERY6 | Sery 6 | Petit Combin | 46.0002 | 7.2459 | 2860 | 10.08.22 | C3 | Carbonate | Mafic | Undisturbed | Yes | Yes |
| SERY7 | Sery 7 | Petit Combin | 45.9993 | 7.2439 | 2880 | 10.08.22 | C3 | Carbonate | Mafic | Undisturbed | Yes | Yes |
| SERY8 | Sery 8 | Petit Combin | 46.0003 | 7.2528 | 2711 | 10.08.22 | C3 | Carbonate | Mafic | Undisturbed | Yes | Yes |
| SERY9 | Sery 9 | Petit Combin | 46.0130 | 7.2629 | 2373 | 10.08.22 | C3 | Carbonate | Mafic | Undisturbed | Yes | Yes |
| FEN_BIG | Lac fenêtre big | Grand St Bernard | 45.8888 | 7.1413 | 2457 | 27.07.22 | C3 | Carbonate | Siliciclastic | Undisturbed | Yes | Yes |
| FEN_MID | Lac fenêtre middle | Grand St Bernard | 45.8830 | 7.1412 | 2496 | 27.07.22 | Others |  | Siliciclastic | Undisturbed | Yes | Yes |
| FEN_SM | Lac fenêtre small | Grand St Bernard | 45.8839 | 7.1447 | 2515 | 27.07.22 | C3 | Carbonate | Siliciclastic | Undisturbed | Yes | No |
| SBCH | Small Bachalpsee | Grindelwald | 46.6674 | 8.0253 | 2258 | 25.08.22 | Others |  | Carbonate | Undisturbed | Yes | Yes |
| HAG | Hagelseewli | Grindelwald | 46.6730 | 8.0358 | 2338 | 25.08.22 | Others |  | Carbonate | Undisturbed | Yes | Yes |
| BCH | Bachsee | Grindelwald | 46.6693 | 8.0216 | 2266 | 25.08.22 | Others |  | Carbonate | Undisturbed | Yes | Yes |
| WA | Wangsersee | Pizol | 46.9788 | 9.4236 | 2205 | 26.09.22 | Others | Carbonate | Siliciclastic | Disturbed | Yes | Yes |
| WILD | Wildsee | Pizol | 46.9700 | 9.3962 | 2435 | 26.09.22 | Others | Carbonate | Carbonate | Undisturbed | Yes | Yes |
| SA | Sassolo | Val Sambuco | 46.4755 | 8.5935 | 2074 | 27.09.22 | Others | Carbonate | Felsic | Undisturbed | Yes | No |
| SUP | Superiore | Val Sambuco | 46.4749 | 8.5851 | 2128 | 27.09.22 | Others | Carbonate | Mafic | Undisturbed | Yes | No |
| SCU | Scuro | Val Sambuco | 46.4781 | 8.5784 | 2259 | 27.09.22 | Others | Carbonate | Carbonate | Disturbed | Yes | No |
| NAR | Naret | Val Sambuco | 46.4754 | 8.5639 | 2308 | 27.09.22 | Others | Carbonate | Carbonate | Disturbed | Yes | Yes |
| LI | Lioson | Col de Mosses | 46.3854 | 7.1286 | 1848 | 30.09.22 | Others | Carbonate | Carbonate | Disturbed | Yes | Yes |
| PL | Petit lac Lioson | Col de Mosses | 46.3843 | 7.1149 | 1918 | 30.09.22 | Others | Carbonate | Carbonate | Disturbed | Yes | Yes |
| PL2 | Petit lac Lioson 2 | Col de Mosses | 46.3843 | 7.1149 | 1918 | 30.09.22 | Others | Carbonate | Carbonate | Disturbed | Yes | No |
| GO | Gouille Petit lac Lioson | Col de Mosses | 46.3829 | 7.1136 | 1928 | 30.09.22 | Others |  | Carbonate | Disturbed | Yes | No |
| LB.S | Lac Bleu 2022 side stream | Arolla | 46.0505 | 7.4801 | 2091 | 01.10.22 | Others |  | Mafic | Undisturbed | No | No |
| LBP | Petit lac bleu 2022 | Arolla | 46.0505 | 7.4801 | 2088 | 01.10.22 | Others | Carbonate | Mafic | Undisturbed | No | No |
| LB2 | Lac Bleu side left | Arolla | 46.0505 | 7.4801 | 2091 | 01.10.22 | Others | Carbonate | Mafic | Undisturbed | Yes | Yes |

**(B) Water chemistry and alpha diversity**

| **Acronym** | **pH** | **Cond** | **Temp** | **O2** | **Ca** | **K** | **Na** | **Mg** | **S** | **Fe** | **Al** | **Mn** | **P** | **Chao1** | **Shannon** |
| --- | --- | --- | --- | --- | --- | --- | --- | --- | --- | --- | --- | --- | --- | --- | --- |
| STE | 8.65 | 316.0 | 13.3 | 9.53 | 1226 | 1371 | 1735 | 8835 | 32363 | 0.0 | 4.0 | 0.0 | 0.0 | 998 | 3.78 |
| GRI | 8.18 | 265.0 | 12.8 | 8.65 | 999 | 1353 | 1595 | 7193 | 23185 | 4.3 | 3.0 | 2.0 | 0.0 | 2457 | 4.06 |
| GRU | 8.93 | 315.0 | 17.1 | 8.53 | 1155 | 1728 | 1300 | 8144 | 42229 | 0.0 | 9.8 | 0.8 | 0.0 | 1502 | 4.26 |
| MOS | 8.08 | 295.0 | 13.0 | 8.81 | 1085 | 1880 | 1242 | 8546 | 33153 | 0.0 | 10.3 | 3.2 | 0.0 | 296 | 2.66 |
| LEI | 9.25 | 250.0 | 18.5 | 8.88 | 819 | 1562 | 1863 | 7874 | 26595 | 1.1 | 23.8 | 1.4 | 0.0 | 1166 | 3.25 |
| TRA | 8.87 | 27.2 | 17.9 | 8.28 | 103 | 704 | 539 | 698 | 629 | 35.9 | 49.8 | 10.5 | 5.5; *0.06 | 917 | 3.24 |
| GRND | 7.30 | 125.6 | 5.6 | 9.33 | 474 | 1708 | 1182 | 1222 | 11015 | 2.3 | 1.2 | 1.6 | 0.0 | 271 | 4.47 |
| GUG | 7.30 | 20.0 | 16.0 | 8.39 | 68 | 985 | 599 | 222 | 550 | 224.0 | 16.2 | 12.2 | 5.2; *0.06 | 993 | 3.03 |
| FAF | 9.10 | 56.7 | 18.4 | 9.70 | 232 | 487 | 298 | 582 | 2392 | 10.4 | 25.3 | 0.2 | 0.0; *0.06 | 408 | 3.23 |
| SCH | 8.60 | 78.1 | 15.8 | 9.44 | 327 | 285 | 979 | 472 | 4967 | 5.2 | 0.9 | 0.1 | 0.0 | 1191 | 3.82 |
| SPI | 8.21 | 19.4 | 11.5 | 9.46 | 62 | 561 | 557 | 146 | 576 | 15.8 | 13.3 | 2.0 | 0.0 | 1630 | 4.02 |
| MIT | 7.71 | 28.6 | 8.4 | 9.48 | 102 | 810 | 614 | 199 | 1021 | 1.8 | 1.3 | 1.8 | 0.0 | 1105 | 3.55 |
| WIR | 7.70 | 7.0 | 9.6 | 8.29 | 19 | 233 | 229 | 80 | 113 | 0.0 | 0.9 | 1.1 | 0.0 | 1365 | 3.41 |
| LEN | 6.85 | 3.1 | 9.2 | 8.75 | 7 | 98 | 95 | 40 | 74 | 0.0 | 0.0 | 0.8 | 0.0 | 803 | 2.71 |
| LV | 7.85 | 31.5 | 10.0 | 9.13 | 122 | 131 | 182 | 775 | 204 | 0.0 | 2.3 | 0.0 | 0.0 | 1348 | 4.34 |
| SLV | 8.29 | 48.0 | 6.5 | 9.30 | 194 | 132 | 344 | 1095 | 328 | 3.6 | 28.5 | 0.1 | 0.0 | 311 | 3.37 |
| OES | 9.07 | 107.8 | 11.4 | 9.24 | 652 | 85 | 105 | 2849 | 3500 | 0.0 | 3.1 | 0.0 | 0.0 | 130 | 3.59 |
| VOR | 7.83 | 10.2 | 8.5 | 8.86 | 32 | 314 | 253 | 90 | 365 | 0.8 | 1.6 | 1.3 | 0.0; *<0.06 | 215 | 3.64 |
| PA1 | 7.67 | 64.3 | 6.8 | 9.99 | 216 | 1315 | 754 | 422 | 5134 | 5.9 | 3.6 | 5.1 | 41.5; *0.10 | 1806 | 4.33 |
| PA2 | 7.67 | 12.8 | 6.3 | 10.43 | 40 | 486 | 271 | 119 | 538 | 12.3 | 11.9 | 1.3 | 0.0; *1.29 | 243 | 2.02 |
| PA3 | 8.21 | 60.4 | 4.9 | 11.07 | 205 | 1125 | 567 | 397 | 5115 | 3.5 | 3.1 | 1.3 | 0.0; *<0.06 | 244 | 3.25 |
| MAR | 8.14 | 57.3 | 4.4 | 10.35 | 235 | 1310 | 494 | 375 | 4968 | 2.5 | 3.9 | 1.4 | 0.0; *<0.06 | 406 | 3.29 |
| SAL | 8.28 | 177.0 | 8.8 | 9.59 | 757 | 135 | 188 | 4143 | 5125 | 0.0 | 6.0 | 0.0 | 0.0 | 232 | 2.96 |
| LB | 8.18 | 256.0 | 3.7 | 10.98 | 1100 | 231 | 1526 | 3208 | 22684 | 0.0 | 6.8 | 0.1 | 0.0 | 141 | 3.61 |
| LBW | 9.28 | 198.3 | 0.1 | 10.98 |  | 2 |  |  |  | 0.1 | 33.4 | 0.4 | 20.3 | 548 | 2.33 |
| LOU | 8.52 | 71.0 | 7.2 | 10.40 | 252 | 9 | 7 | 78 | 45 | 0.0 | 0.1 | 0.0 | 0.0 | 1104 | 2.86 |
| TAN | 8.48 | 189.0 | 19.9 | 12.50 | 570 | 18 | 19 | 79 | 26 | 0.0 | 0.8 | 0.0 | 0.0 | 546 | 2.96 |
| CHAT | 7.73 | 85.0 | 15.5 | 8.18 | 308 | 13 | 10 | 55 | 235 | 0.1 | 0.5 | 0.1 | 0.0 | 1664 | 2.13 |
| NOIR | 8.64 | 38.7 | 17.5 | 8.61 | 144 | 2 | 5 | 40 | 11 | 0.0 | 0.4 | 0.0 | 0.1 | 325 | 2.44 |
| ILL | 8.45 | 117.3 | 16.3 | 8.68 | 274 | 8 | 19 | 225 | 83 | 0.0 | 0.1 | 0.0 | 0.0 | 525 | 1.96 |
| ARPI | 7.66 | 208.0 | 11.0 | 9.84 | 815 | 23 | 50 | 84 | 805 | 0.0 | 0.2 | 0.0 | 0.0 | 871 | 2.41 |
| MASSER | 6.81 | 101.1 | 21.6 | 7.53 | 35 | 9 | 16 | 4 | 10 | 0.1 | 0.5 | 0.0 | 0.0 | 529 | 2.94 |
| GEISS | 6.42 | 11.6 | 18.3 | 7.92 | 32 | 5 | 5 | 15 | 12 | 0.0 | 0.0 | 0.0 | 0.1 | 231 | 3.71 |
| SERY1 | 6.83 | 16.2 | 16.5 | 7.05 | 69 | 4 | 6 | 4 | 4 | 0.6 | 0.2 | 0.0 | 0.1 | 266 | 2.38 |
| SERY2 | 7.22 | 18.7 | 18.6 | 7.58 | 87 | 3 | 3 | 3 | 4 | 0.6 | 0.3 | 0.1 | 0.2; *0.10 | 472 | 2.47 |
| SERY3 | 9.50 | 68.5 | 9.8 | 14.39 | 307 | 10 | 14 | 18 | 10 | 0.1 | 0.4 | 0.1 | 0.0; *0.13 | 645 | 2.53 |
| SERY4 | 8.64 | 70.8 | 12.8 | 10.14 | 330 | 14 | 15 | 14 | 10 | 0.0 | 0.3 | 0.0 | 0.0 | 326 | 1.49 |
| SERY5 | 7.96 | 59.1 | 15.9 | 7.76 | 276 | 15 | 6 | 19 | 5 | 0.0 | 0.5 | 0.0 | 0.0; *0.13 | 402 | 2.81 |
| SERY6 | 7.64 | 41.8 | 15.9 | 7.80 | 139 | 5 | 2 | 63 | 49 | 0.2 | 0.3 | 0.1 | 0.0 | 523 | 2.96 |
| SERY7 | 7.33 | 51.4 | 15.7 | 7.71 | 176 | 8 | 2 | 76 | 63 | 0.1 | 0.5 | 0.0 | 0.0 | 520 | 1.84 |
| SERY8 | 8.60 | 71.0 | 10.8 | 10.73 | 258 | 9 | 9 | 83 | 89 | 0.0 | 0.2 | 0.0 | 0.0; *0.19 | 446 | 2.32 |
| SERY9 | 7.39 | 24.8 | 18.8 | 8.13 | 97 | 5 | 6 | 16 | 25 | 0.1 | 0.4 | 0.0 | 0.0; *0.16 | 379 | 2.77 |
| FEN_BIG | 8.56 | 264.0 | 18.3 | 8.78 | 932 | 25 | 20 | 297 | 952 | 0.0 | 0.2 | 0.0 | 0.0 | 511 | 3.69 |
| FEN_MID | 7.72 | 68.8 | 19.3 | 7.75 |  |  |  |  |  |  |  |  |  | 530 | 3.42 |
| FEN_SM | 8.79 | 305.0 | 18.3 | 8.71 | 1004 | 27 | 12 | 444 | 1063 | 0.0 | 0.1 | 0.1 | 0.0 |  |  |
| SBCH | 9.22 | 108.1 | 22.5 | 13.38 |  |  |  |  |  |  |  |  |  | 1222 | 2.79 |
| HAG | 8.57 | 563.0 | 12.5 | 9.52 |  |  |  |  |  |  |  |  |  | 503 | 3.79 |
| BCH | 8.86 | 148.8 | 15.4 | 9.35 |  |  |  |  |  |  |  |  |  | 531 | 3.42 |
| WA | 8.80 | 66.9 | 6.8 | 10.31 | 9 | 0 | 0 | 0 | 0 | 0.1 |  | 0.0 | 0.0 | 785 | 2.93 |
| WILD | 7.83 | 54.7 | 5.2 | 9.52 | 5 | 0 | 0 | 0 | 0 | 0.0 |  | 0.0 | 0.0 | 303 | 3.94 |
| SA | 7.35 | 11.3 | 9.3 | 9.46 | 1 | 0 | 0 | 0 | 0 | 0.0 |  | 0.0 | 0.0 | 232 | 2.96 |
| SUP | 8.76 | 11.2 | 10.3 | 9.37 | 1 | 0 | 0 | 0 | 0 | 0.0 |  | 0.0 | 0.0 |  |  |
| SCU | 8.13 | 61.5 | 9.5 | 8.86 | 7 | 0 | 0 | 0 | 0 | 0.0 |  | 0.0 | 0.0 |  |  |
| NAR | 8.06 | 133.2 | 9.1 | 10.38 | 1 | 0 | 0 | 0 | 0 | 0.0 |  | 0.0 | 0.0 | 764 | 3.84 |
| LI | 8.27 | 166.8 | 9.5 | 9.80 | 27 | 0 | 0 | 3 | 2 | 0.0 |  | 0.0 | 0.0 | 505 | 2.05 |
| PL | 8.13 | 142.1 | 4.7 | 10.80 | 15 | 0 | 0 | 0 | 0 | 0.0 |  | 0.0 | 0.0 | 1712 | 4.69 |
| PL2 | 8.14 | 79.1 | 4.4 | 10.74 | 12 | 1 | 0 | 0 | 0 | 0.0 |  | 0.0 | 0.0 |  |  |
| GO | 8.10 | 100.8 | 5.0 | 11.03 |  |  |  |  |  |  |  |  |  |  |  |
| LB.S | 8.14 | 258.0 | 3.1 | 10.93 |  |  |  |  |  |  |  |  |  |  |  |
| LBP | 8.10 | 258.0 | 2.9 | 10.86 | 24 | 0 | 0 | 1 | 12 | 0.0 |  | 0.0 | 0.0 |  |  |
| LB2 | 8.14 | 255.0 | 3.1 | 10.85 | 35 | 0 | 0 | 2 | 21 | 0.0 |  | 0.0 | 0.0 | 166 | 2.96 |

**Table S2.** Permutational multivariate analysis of variance (PERMANOVA) of Bray–Curtis dissimilarity among the 41 lakes with complete data. (A) Models fitted with adonis2 (terms added sequentially, 999 permutations): Model 1, spatial variables; Model 2, water chemistry; Model 3, spatial variables and chemistry; Model 4, additionally weathering group, geochemical cluster and disturbance status. (B) Each predictor tested alone (9,999 permutations). Weathering_g, weathering group; Cluster_geo, geochemical cluster; Status, disturbance status; DOY, day of year; Alt, altitude; Area_sqm, lake area.

**(A) Sequential models**

| **Model** | **Term** | **Df** | **SumOfSqs** | **R²** | **F** | **p** |
| --- | --- | --- | --- | --- | --- | --- |
| Model 1: spatial | Latitude | 1 | 0.9185 | 0.0549 | 2.315 | 0.001 |
| Model 1: spatial | Longitude | 1 | 0.494 | 0.0295 | 1.245 | 0.125 |
| Model 1: spatial | Alt | 1 | 0.5317 | 0.0318 | 1.34 | 0.069 |
| Model 1: spatial | Area_sqm | 1 | 0.5025 | 0.03 | 1.267 | 0.08 |
| Model 1: spatial | Residual | 36 | 14.2809 | 0.8537 |  |  |
| Model 1: spatial | Total | 40 | 16.7277 | 1 |  |  |
| Model 2: chemistry | K | 1 | 0.6277 | 0.0375 | 1.613 | 0.016 |
| Model 2: chemistry | Fe | 1 | 0.4452 | 0.0266 | 1.144 | 0.185 |
| Model 2: chemistry | Al | 1 | 0.468 | 0.028 | 1.202 | 0.142 |
| Model 2: chemistry | P | 1 | 0.4311 | 0.0258 | 1.108 | 0.261 |
| Model 2: chemistry | pH | 1 | 0.5211 | 0.0312 | 1.339 | 0.074 |
| Model 2: chemistry | Cond | 1 | 0.5031 | 0.0301 | 1.293 | 0.086 |
| Model 2: chemistry | Temp | 1 | 0.8071 | 0.0483 | 2.074 | 0.002 |
| Model 2: chemistry | O2 | 1 | 0.4705 | 0.0281 | 1.209 | 0.157 |
| Model 2: chemistry | Residual | 32 | 12.454 | 0.7445 |  |  |
| Model 2: chemistry | Total | 40 | 16.7277 | 1 |  |  |
| Model 3: spatial + chemistry | Latitude | 1 | 0.9185 | 0.0549 | 2.466 | 0.001 |
| Model 3: spatial + chemistry | Longitude | 1 | 0.494 | 0.0295 | 1.326 | 0.075 |
| Model 3: spatial + chemistry | Alt | 1 | 0.5317 | 0.0318 | 1.427 | 0.038 |
| Model 3: spatial + chemistry | Area_sqm | 1 | 0.5025 | 0.03 | 1.349 | 0.038 |
| Model 3: spatial + chemistry | K | 1 | 0.5088 | 0.0304 | 1.366 | 0.06 |
| Model 3: spatial + chemistry | Fe | 1 | 0.396 | 0.0237 | 1.063 | 0.366 |
| Model 3: spatial + chemistry | Al | 1 | 0.4646 | 0.0278 | 1.247 | 0.09 |
| Model 3: spatial + chemistry | P | 1 | 0.4175 | 0.025 | 1.121 | 0.244 |
| Model 3: spatial + chemistry | pH | 1 | 0.4401 | 0.0263 | 1.182 | 0.151 |
| Model 3: spatial + chemistry | Cond | 1 | 0.3695 | 0.0221 | 0.992 | 0.453 |
| Model 3: spatial + chemistry | Temp | 1 | 0.7718 | 0.0461 | 2.072 | 0.002 |
| Model 3: spatial + chemistry | O2 | 1 | 0.4828 | 0.0289 | 1.296 | 0.084 |
| Model 3: spatial + chemistry | Residual | 28 | 10.4298 | 0.6235 |  |  |
| Model 3: spatial + chemistry | Total | 40 | 16.7277 | 1 |  |  |
| Model 4: full (+ weathering, cluster, status) | Latitude | 1 | 0.9185 | 0.0549 | 2.525 | 0.001 |
| Model 4: full (+ weathering, cluster, status) | Longitude | 1 | 0.494 | 0.0295 | 1.358 | 0.067 |
| Model 4: full (+ weathering, cluster, status) | Alt | 1 | 0.5317 | 0.0318 | 1.462 | 0.033 |
| Model 4: full (+ weathering, cluster, status) | Area_sqm | 1 | 0.5025 | 0.03 | 1.381 | 0.033 |
| Model 4: full (+ weathering, cluster, status) | K | 1 | 0.5088 | 0.0304 | 1.399 | 0.05 |
| Model 4: full (+ weathering, cluster, status) | Fe | 1 | 0.396 | 0.0237 | 1.089 | 0.307 |
| Model 4: full (+ weathering, cluster, status) | Al | 1 | 0.4646 | 0.0278 | 1.277 | 0.069 |
| Model 4: full (+ weathering, cluster, status) | P | 1 | 0.4175 | 0.025 | 1.148 | 0.194 |
| Model 4: full (+ weathering, cluster, status) | pH | 1 | 0.4401 | 0.0263 | 1.21 | 0.13 |
| Model 4: full (+ weathering, cluster, status) | Cond | 1 | 0.3695 | 0.0221 | 1.016 | 0.407 |
| Model 4: full (+ weathering, cluster, status) | Temp | 1 | 0.7718 | 0.0461 | 2.122 | 0.001 |
| Model 4: full (+ weathering, cluster, status) | O2 | 1 | 0.4828 | 0.0289 | 1.327 | 0.079 |
| Model 4: full (+ weathering, cluster, status) | Weathering_g | 3 | 1.3519 | 0.0808 | 1.239 | 0.034 |
| Model 4: full (+ weathering, cluster, status) | Cluster_geo | 2 | 0.6901 | 0.0413 | 0.948 | 0.605 |
| Model 4: full (+ weathering, cluster, status) | Status | 1 | 0.385 | 0.023 | 1.058 | 0.346 |
| Model 4: full (+ weathering, cluster, status) | Residual | 22 | 8.0029 | 0.4784 |  |  |
| Model 4: full (+ weathering, cluster, status) | Total | 40 | 16.7277 | 1 |  |  |

**(B) Predictors tested alone**

| **Predictor** | **R²** | **p** | **Significance** |
| --- | --- | --- | --- |
| Latitude | 0.0549 | 0.0003 | *** |
| Longitude | 0.0484 | 0.0009 | *** |
| Alt | 0.0361 | 0.0302 | * |
| Area_sqm | 0.0285 | 0.1695 | ns |
| K | 0.0375 | 0.0225 | * |
| Fe | 0.0254 | 0.4441 | ns |
| Al | 0.0299 | 0.1377 | ns |
| P | 0.029 | 0.1178 | ns |
| pH | 0.0351 | 0.0363 | * |
| Cond | 0.0393 | 0.0127 | * |
| Temp | 0.0572 | 0.0001 | *** |
| O2 | 0.0353 | 0.0313 | * |
| Na | 0.0402 | 0.0088 | ** |
| Ca | 0.0428 | 0.0049 | ** |
| Mg | 0.0365 | 0.0237 | * |
| S | 0.0356 | 0.0265 | * |
| Mn | 0.0257 | 0.3992 | ns |
| Cluster_geo | 0.0599 | 0.0781 | ns |
| Weathering_g | 0.1315 | 0.0001 | *** |
| Status | 0.0294 | 0.1699 | ns |
| DOY | 0.0507 | 0.0007 | *** |

**Table S3.** Genera forming the exclusive core of Cluster 2: the 372 OTUs that are core members in the three Cluster 2 lakes and not in the other lakes. OTUs, number of OTUs per genus; unclassified, no genus assignment.

| **Class** | **Genus** | **OTUs** |
| --- | --- | --- |
| Gammaproteobacteria | Rhodoferax | 43 |
| Gammaproteobacteria | Limnohabitans | 34 |
| Parcubacteria | unclassified | 26 |
| Actinobacteria | hgcI clade | 25 |
| Gammaproteobacteria | unclassified | 18 |
| Gammaproteobacteria | Polynucleobacter | 16 |
| Bacteroidia | Flavobacterium | 11 |
| Gammaproteobacteria | Undibacterium | 10 |
| Alphaproteobacteria | unclassified | 9 |
| Gammaproteobacteria | Acidovorax | 7 |
| Gammaproteobacteria | Polaromonas | 7 |
| Bacteroidia | Sediminibacterium | 7 |
| Actinobacteria | Candidatus Planktophila | 6 |
| Gammaproteobacteria | Rhizobacter | 5 |
| Verrucomicrobiae | unclassified | 5 |
| Gammaproteobacteria | Candidatus Symbiobacter | 4 |
| Gammaproteobacteria | Pelomonas | 4 |
| Gracilibacteria | unclassified | 4 |
| vadinHA49 | unclassified | 4 |
| Gammaproteobacteria | Aquabacterium | 3 |
| Gammaproteobacteria | Candidatus Methylopumilus | 3 |
| Bacteroidia | Fluviicola | 3 |
| Gammaproteobacteria | Methylotenera | 3 |
| Actinobacteria | Mycobacterium | 3 |
| Gammaproteobacteria | Noviherbaspirillum | 3 |
| Alphaproteobacteria | Phenylobacterium | 3 |
| Gammaproteobacteria | Ramlibacter | 3 |
| ABY1 | unclassified | 3 |
| Bacteroidia | unclassified | 3 |
| Planctomycetes | unclassified | 3 |
| Alphaproteobacteria | alphaI cluster | 2 |
| Actinobacteria | Aurantimicrobium | 2 |
| Omnitrophia | Candidatus Omnitrophus | 2 |
| Verrucomicrobiae | Cephaloticoccus | 2 |
| Phycisphaerae | CL500-3 | 2 |
| Gammaproteobacteria | Curvibacter | 2 |
| Verrucomicrobiae | LD29 | 2 |
| Gammaproteobacteria | Leptothrix | 2 |
| Alphaproteobacteria | Methylorosula | 2 |
| Alphaproteobacteria | Novosphingobium | 2 |
| Cyanobacteriia | Planktothrix NIVA-CYA 15 | 2 |
| Bacteroidia | Pseudarcicella | 2 |
| Alphaproteobacteria | Pseudorhodobacter | 2 |
| Alphaproteobacteria | Rhodobacter | 2 |
| Gammaproteobacteria | Sphaerotilus | 2 |
| Chlamydiae | unclassified | 2 |
| Gammaproteobacteria | AAP99 | 1 |
| Gammaproteobacteria | Acinetobacter | 1 |
| Gammaproteobacteria | Aeromonas | 1 |
| Alphaproteobacteria | Allorhizobium-Neorhizobium-Pararhizobium-Rhizobium | 1 |
| Alphaproteobacteria | Alsobacter | 1 |
| Synergistia | Aminivibrio | 1 |
| Alphaproteobacteria | Asticcacaulis | 1 |
| Bdellovibrionia | Bdellovibrio | 1 |
| Alphaproteobacteria | Bosea | 1 |
| Alphaproteobacteria | Bradyrhizobium | 1 |
| Alphaproteobacteria | Brevundimonas | 1 |
| Gammaproteobacteria | Candidatus Accumulibacter | 1 |
| Alphaproteobacteria | Candidatus Megaira | 1 |
| Chlamydiae | Candidatus Metachlamydia | 1 |
| Vampirivibrionia | Candidatus Obscuribacter | 1 |
| Alphaproteobacteria | Caulobacter | 1 |
| Verrucomicrobiae | Chthoniobacter | 1 |
| Actinobacteria | Corynebacterium | 1 |
| Verrucomicrobiae | Diplosphaera | 1 |
| Gammaproteobacteria | Duganella | 1 |
| Verrucomicrobiae | FukuN18 freshwater group | 1 |
| Alphaproteobacteria | FukuN57 | 1 |
| Gammaproteobacteria | GOUTA6 | 1 |
| Gammaproteobacteria | Herbaspirillum | 1 |
| Gammaproteobacteria | Hydrogenophaga | 1 |
| Gammaproteobacteria | Janthinobacterium | 1 |
| Gammaproteobacteria | Kinneretia | 1 |
| Verrucomicrobiae | Lacunisphaera | 1 |
| Gammaproteobacteria | Leptothrix sp. FC_170 | 1 |
| Gammaproteobacteria | Massilia | 1 |
| Alphaproteobacteria | Methylobacterium-Methylorubrum | 1 |
| Gammaproteobacteria | Nevskia | 1 |
| Gammaproteobacteria | OM43 clade | 1 |
| Verrucomicrobiae | Opitutus | 1 |
| Polyangia | Pajaroellobacter | 1 |
| Bacteroidia | Parasediminibacterium | 1 |
| Gammaproteobacteria | Paucibacter | 1 |
| Bdellovibrionia | Peredibacter | 1 |
| Gammaproteobacteria | Piscinibacter | 1 |
| Actinobacteria | Pseudoclavibacter | 1 |
| Alphaproteobacteria | Pseudolabrys | 1 |
| Gammaproteobacteria | Pseudomonas | 1 |
| Actinobacteria | Rhodococcus | 1 |
| Alphaproteobacteria | Rhodovarius | 1 |
| Clostridia | Romboutsia | 1 |
| Alphaproteobacteria | Roseococcus | 1 |
| Gammaproteobacteria | RS62 marine group | 1 |
| Gammaproteobacteria | Simplicispira | 1 |
| Alphaproteobacteria | Sphingomonas | 1 |
| Alphaproteobacteria | Sphingorhabdus | 1 |
| Acidimicrobiia | unclassified | 1 |
| Actinobacteria | unclassified | 1 |
| Babeliae | unclassified | 1 |
| Berkelbacteria | unclassified | 1 |
| Lentisphaeria | unclassified | 1 |
| Oligoflexia | unclassified | 1 |
| Omnitrophia | unclassified | 1 |
| Saccharimonadia | unclassified | 1 |
| Sericytochromatia | unclassified | 1 |
| SL56 marine group | unclassified | 1 |
| Gammaproteobacteria | Vogesella | 1 |
| Gammaproteobacteria | Xylophilus | 1 |
